# Intramolecular Epitope Valency Controls B Cell Affinity Maturation upon Malaria Nanoparticle Vaccination

**DOI:** 10.64898/2026.12.04.771345

**Authors:** Sandro Hoffmann, Julia Ludwig, Adnan Muratovic, Matthew Jackman, Giulia Costa, Anna Obraztsova, Leonard Lintzen, Opeyemi Ernest Oludada, Katherine Prieto, Fabian Heide, Elaine Thai, Christine Niesik, Yasmin Bergmann, Elena A. Levashina, Jean-Philippe Julien, Hedda Wardemann

## Abstract

Multivalent antigens with repeating epitopes are potent B cell activators, but how intramolecular epitope valency influences clonal selection and antibody affinity maturation remains unclear. The circumsporozoite protein (CSP) of *Plasmodium falciparum* (Pf), whose central repeat domain is the major target of protective antibodies and key component of licensed malaria vaccines, provides a relevant model to address this question. Using two adjuvanted PfCSP nanoparticles differing only in repeat length, we show that lowering the intramolecular valency induced sustained germinal center responses and elicited higher-avidity serum antibodies with superior parasite-inhibitory activity in mice with no negative impact on the overall magnitude of the response. Structural and functional monoclonal antibody-based repertoire analyses revealed divergent B cell selection and limited affinity maturation after long-repeat immunization as underlying mechanism. Thus, we identify repeat epitope valency as a critical parameter for the design of improved vaccines against PfCSP and potentially other multivalent antigens.

## INTRODUCTION

Most licensed human vaccines protect through humoral immunity^1^. Therefore, their efficacy depends largely on the magnitude and quality of B cell and antibody responses. In particular, protein-based subunit vaccines are often poorly immunogenic and require strategies to improve the magnitude of the antibody response^2^. While adjuvants are used to broaden the overall immune activation, a more focused approach to strengthen B cell responses is the use of virus-like particle (VLP) and nanoparticle platforms that resemble pathogen surfaces^3–5^. The arrayed display of antigens promotes B-cell receptor (BCR) engagement and lowers the affinity threshold for B cell activation, thereby increasing immunogenicity and the magnitude of the response through increased antigen valency.

In contrast, controlling the quality of vaccination-induced antibody responses remains more challenging. Structure-guided vaccine approaches address this problem by identifying epitopes targeted by protective antibodies and engineering immunogens that focus the B cell response on these sites^6^. Presentation of these antigens on multivalent delivery platforms combines the advantages of both approaches, increasing the potency and magnitude of the humoral response^7–9^. While these studies have significantly advanced rational vaccine design and the development of more efficacious vaccine candidates, many natural antigens harbor highly repetitive epitopes and are therefore intrinsically multivalent. Examples include bacterial polysaccharides but also parasite antigens such as circumsporozoite protein (CSP) of the human malaria parasite *Plasmodium falciparum* (Pf)^10,11^.

Historic immunological studies with repetitive model antigens such as haptens and bacterial polysaccharides established that high intramolecular epitope valency leads to strong B cell activation and rapid T cell independent differentiation into antibody-secreting cells^12–14^. While these responses generate high antibody titers quickly, they are typically of low quality. Coupling repetitive antigens to T cell epitopes can overcome these limitations by inducing germinal center reactions^15^. Within these anatomical structures in secondary lymphoid organs, B cells somatically mutate their immunoglobulin (Ig) genes and undergo T cell-mediated positive selection if their BCRs show improved antigen binding^16^. Thus, the quality of vaccine responses against such multivalent antigens critically depends on the induction of germinal center reactions. However, whether intramolecular epitope valency shapes the clonal selection and affinity maturation process during T-cell-dependent responses remains poorly understood.

The B cell response to PfCSP provides a clinically relevant system to address this question. The two available malaria vaccines, RTS,S/AS01 and R21/Matrix-M, target PfCSP and induce protective antibodies against highly conserved repeating asparagine-alanine-asparagine-proline (NANP) motifs in its central domain that can prevent Pf transmission to the human host by infected female *Anopheles* mosquitoes^11,17,18^. Both are hepatitis B surface antigen-based VLP vaccines that contain 18 tandem NANP motifs and the complete PfCSP C terminus, which contains several well characterized T helper cell epitopes^17,18^. Although both vaccines induce strong anti-NANP antibody responses, their efficacy is limited^19,20^.

Recent studies have shown that potent human anti-PfCSP antibodies target not only NANP motifs but also epitopes within the junctional region between the N terminus and the repeat domain, which is not included in RTS,S/AS01 or R21/Matrix-M^21–26^. Accordingly, efforts to develop improved PfCSP-based vaccines have focused on inducing responses against these sites by reducing the number of NANP motifs and eliciting antibodies cross-reactive with the junctional and repeat domain epitopes^27–35^. Such cross-reactivity has been associated with higher affinity and greater parasite-inhibitory activity than epitope-specific recognition^26,36^. However, these studies have produced variable outcomes, likely reflecting differences in antigen display, vaccine platform, model systems, and experimental readouts^27–35^. Although they collectively underscore the importance of achieving sufficient antibody titers for protection, they did not address the molecular mechanisms that shape antibody quality. In particular, it remains unclear whether NANP repeat valency influences B cell clonal selection and affinity maturation, thereby promoting or constraining the development of high-affinity anti-PfCSP antibodies and ultimately determining the quality of the humoral response.

Here, we determined the effect of intramolecular epitope valency on B cell responses to PfCSP nanoparticle vaccination in wildtype C57BL/6J mice with naturally diverse B cell repertoire. We show that reducing the repeat valency relative to the number of NANP motifs in the available malaria vaccines favors the selection of affinity-matured B cell clones that recognize repeat and junctional epitopes and express antibodies with high functional activity. Our findings reveal a trade-off between the kinetic, magnitude and quality of antibody responses to PfCSP and identify intramolecular epitope valency as a tunable parameter for designing vaccines against multivalent antigens.

## RESULTS

### The NANP repeat length of PfCSP FtNP immunogens determines the degree of B cell activation

To determine whether differences in the length of the PfCSP repeat domain influenced B cell activation, we compared the responses to two self-assembling nanoparticle immunogens that only differed in the number of NANP motifs (Fig. 1). Both immunogens were composed of 24 *Helicobacter pylori* (Hp) apoferritin monomers genetically fused to either 5 (short repeat; SR)^29^, or 18 (long repeat; LR) NANP motifs and the PfCSP junction via a short linker at their N terminus and a potent pan-DR T helper cell epitope (PADRE) at the C terminus^37^ (Fig. 1A). Self-assembly of 24 apoferritin (Ft) monomers leads to the formation of PfCSP Ft nanoparticles (PfCSP FtNPs) that display the PfCSP junction and repeat components on the surface of the particle and PADRE inside of the hollow nanocage^29^. Measurements of the molecular mass and size of the two PfCSP FtNPs after incubation with excess Fab fragments derived from a high-affinity anti-NANP antibody (1210_V50I^38^) using field-flow fractionation multiangle light-scattering (FFF-MALS) revealed a greater total mass (8.0 MDa vs. 2.48 MDa) and higher calculated stoichiometries (1:150 vs. 1:37) for complexes with the LR than the SR PfCSP FtNP (Fig. 1B). These differences in the number of accessible epitopes for soluble antibodies were associated with differences in BCR stimulation experiments with two Ig gene transgenic B cell lines expressing 1210_V50I or 1210, a version lacking the V50I mutation with about 10-fold lower anti-NANP affinity^38^. *In vitro* stimulation with LR PfCSP FtNP induced stronger Ca²⁺flux responses than SR PfCSP FtNP in both cell lines, independently of their BCR binding strength (Fig. 1C and D).

**Figure 1:**
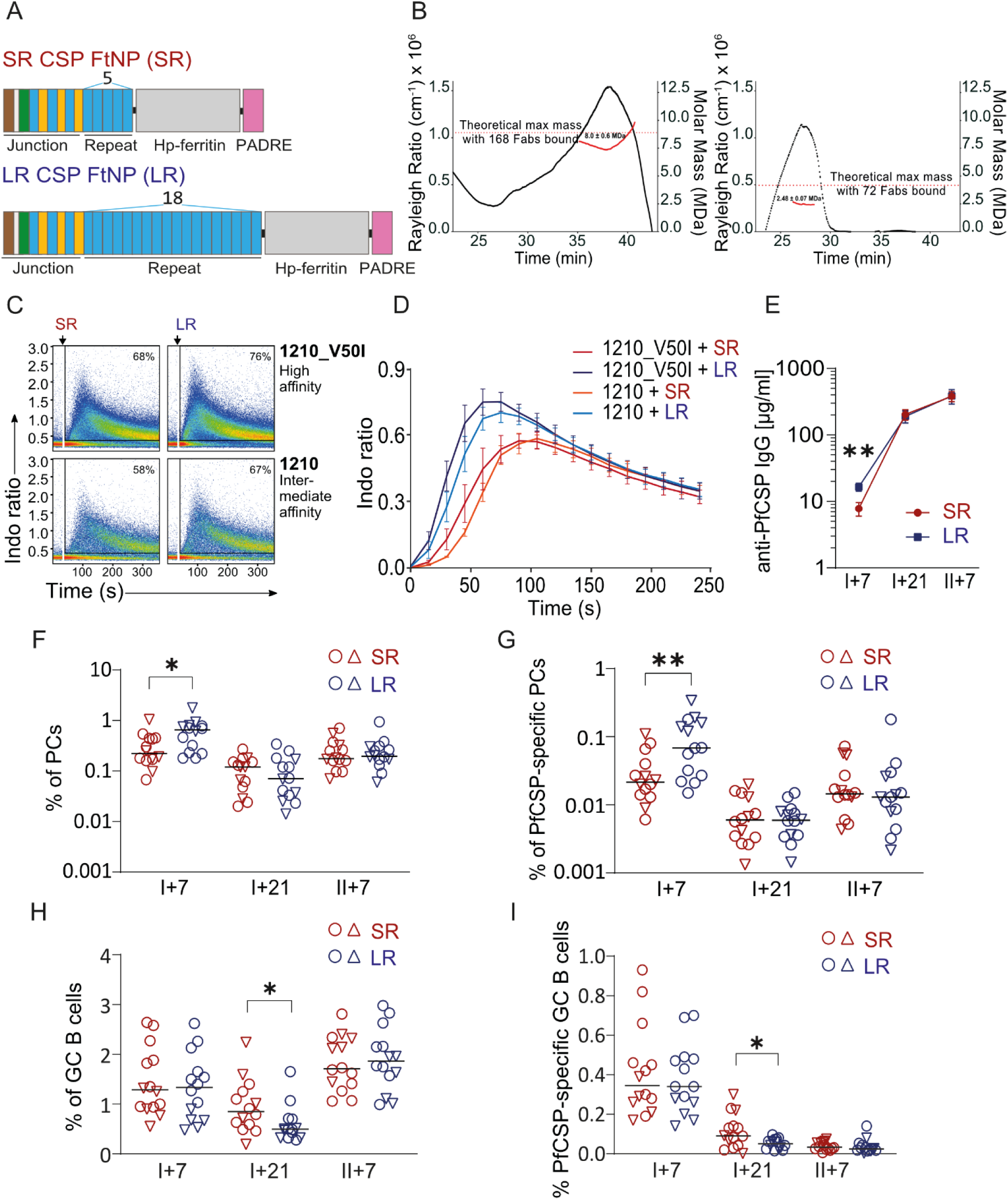
High NANP valency is associated with strong B cell activation and high early anti-PfCSP serum IgG responses. **(A)** Schematic representation of short-repeat (SR) and long-repeat (LR) CSP FtNPs comprising the PfCSP junction and repeat domain with 5 (SR) or 18 (LR) NANP motifs (blue), genetically fused to *H. pylori* apoferritin (gray) and the pan-DR T cell epitope PADRE (pink) and separated by flexible linkers (black lines)^29, 37^. NANP-like amino acid motifs within the PfCSP junction are indicated (KQPA, brown; DG, white; NPDP, green; NVDP, yellow). **(B)** FFF-MALS analysis of LR (left) and SR (right) CSP FtNPs complexed with 1210_V50I Fab fragments. Black lines indicate refractive index (RI) measurements, solid red lines indicate calculated molar masses, and horizontal dotted red lines indicate the theoretical maximal masses of fully saturated CSP FtNP:Fab complexes should all repeats be occupied by Fabs. **(C and D)** B cell lines expressing the NANP-specific BCRs 1210_V50I or 1210, with high (1.79×10^−10^ M) or intermediate (1.77×10^−8^ M) affinity for NANP, respectively (26), were stimulated *in vitro* with SR or LR CSP FtNPs, and B cell activation was assessed by calcium flux in six independent experiments. **(C)** Calcium flux kinetics from one representative experiment. The percentage of activated cells is indicated. **(D)** Median activation strength and SEM. **(E–I) (E)** Anti-PfCSP serum IgG responses measured by ELISA (n=14). Frequencies of total **(F)** and PfCSP-reactive **(G)** LN plasma cells (PCs) among total leukocytes or total PC, respectively. Frequencies of total **(H)** and PfCSP-reactive **(I)** germinal center (GC) B cells among total B cells or total GC B cells, respectively. **(F-I)** Symbols (triangles and circles) represent individual animals from the two different immunization experiments. **(D and E-I)** Arithmetic means are indicated. Statistically significant differences were calculated by two-tailed Mann–Whitney test (*p < 0.05; **p < 0.01).

To determine whether the LR PfCSP FtNP also induced stronger B cell responses *in vivo,* we immunized C57BL/6 mice subcutaneously in two independent experiments following a prime-boost regimen with the SR or LR PfCSP FtNPs formulated in Sigma Adjuvant System (SAS), an oil-in-water emulsion containing monophosphoryl lipid A and mycobacterial cell wall components. Serum, lymph node (LN), spleen and bone marrow samples were collected seven and twenty-one days after priming (I+7 and I+21) and seven days after boosting four weeks after the prime (II+7) to assess humoral and cellular responses by ELISA and flow cytometry, respectively (Fig. 1 E-I, Supplementary Fig. S1).

All mice mounted robust anti-PfCSP serum IgG responses that reached comparable levels at days I+21 and II+7 (Fig. 1E). At I+7, however, the anti-PfCSP serum IgG levels were significantly higher in mice immunized with LR than the SR immunogen. This stronger early response at I+7 was accompanied by significantly higher frequencies of total and PfCSP-reactive LN plasma cells (PCs) (Fig. 1F and G). By I+21, the plasma cell frequencies had declined to similar levels and remained comparable between groups following the boost.

Thus, consistent with the stronger B cell activation *in vitro*, the higher NANP epitope valency of the LR immunogen was associated with enhanced anti-PfCSP serum IgG and plasma cell responses one week after priming. These differences converged by I+21 and remained comparable after booster immunization.

Analysis of the germinal center (GC) response showed no differences in the frequencies of total or PfCSP-reactive GC B cells between the groups seven days after the prime (I+7) or boost (II+7); (Fig. 1H and I). At I+21, however, the frequencies of total and PfCSP-reactive GC B cells were higher in mice immunized with the SR immunogen. These findings suggest that the LR immunogen promotes stronger early plasma cell differentiation without influencing the induction of GC responses, but potentially negatively impacting their duration.

### Higher quality humoral responses after immunization with the SR immunogen

To assess whether the repeat domain length influenced the epitope specificity of the humoral response, we measured the response against the NANP repeat and PfCSP junction in separate ELISAs (Fig. 2A and B). We focused our analysis on days I+21 and II+7 when both groups showed similar anti-PfCSP titers (Fig. 1E). At both time points, the anti-repeat responses were comparable between groups, but the SR immunogen elicited significantly higher anti-junction IgG levels, particularly after boosting (Fig. 2A and B). Accordingly, the ratios of anti-junction compared with anti-repeat antibodies relative to the overall anti-PfCSP serum IgG responses, were higher in the SR group (Supplementary Fig. 2A and B). Thus, reducing the NANP-repeat length had no negative impact on the overall anti-PfCSP or anti-repeat IgG responses, but increased the humoral response against the PfCSP junction.

**Figure 2:**
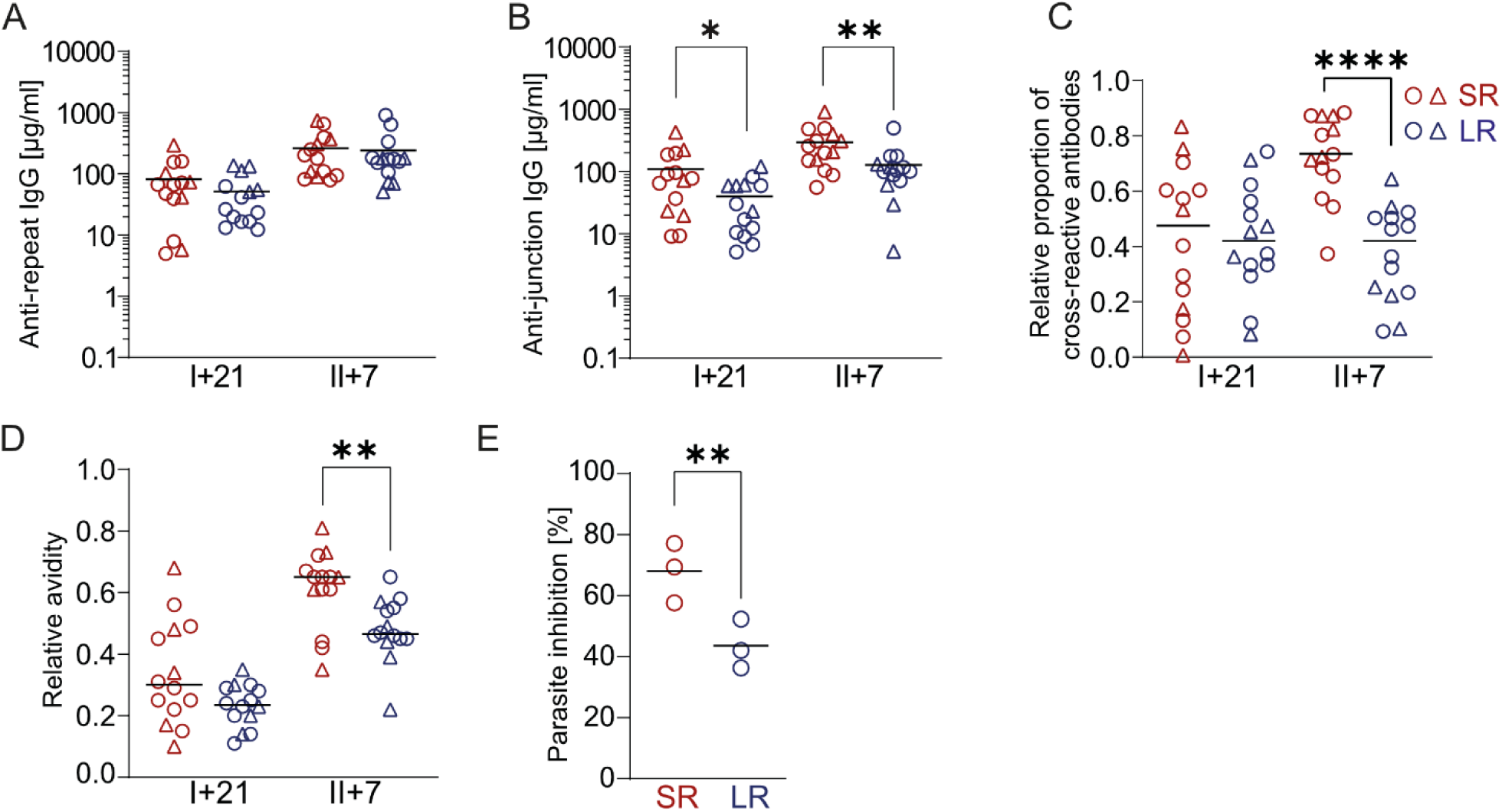
Immunization with SR CSP FtNPs induces cross-reactive high-avidity anti-PfCSP serum IgG responses with superior parasite inhibitory activity. Humoral analyses were performed with serum samples obtained from the same two independent SR and LR CSP FtNP immunization experiments described in Figure 1 with n = 5 (triangles) and n = 9 (circles) mice per group. **(A–D)** Anti-repeat **(A)** and anti-junction **(B)** serum IgG concentrations, relative proportion of junction and repeat cross-reactive serum IgG antibodies **(C)**, and relative avidity of anti-PfCSP serum IgG **(D)**, measured by ELISA. **(E)** Parasite inhibitory activity of pooled sera collected 7 days after boost immunization (II+7) with SR or LR CSP FtNPs determined by Pf sporozoite hepatocyte traversal assays. Pooled sera were adjusted to 100 μg/mL anti-NANP IgG concentration and diluted 1:100 in the assay. Symbols represent data from three independent traversal assays. **(A-E)** Arithmetic means are indicated. Statistically significant differences were calculated by two-tailed Mann–Whitney test (*P < 0.05; **P < 0.01; ****P < 0.0001).

The NPDP and NVDP motifs in the PfCSP junction show a high degree of structural similarity with the NANP motifs in the repeat domain^26^. In humans, this facilitates the development of cross-reactive antibodies during the anti-PfCSP affinity maturation process^26^. To determine whether such cross-reactive anti-PfCSP antibodies were also elicited in immunized mice, we performed anti-NANP ELISAs following pre-incubation of the sera with the PfCSP peptide used in the anti-junction ELISAs (Supplementary Fig. 2C). The relative loss of signal compared to the untreated sera was used as an indirect measure of the fraction of cross-reactive antibodies in each sample (Fig. 2C). At day I+21, the relative proportion of cross-reactive antibodies was similar between the two groups and remained unchanged following boosting with the LR immunogen. In contrast, boosting with the SR immunogen significantly increased the fraction of cross-reactive antibodies, indicating that the reduced length of the NANP repeat promoted their generation.

To determine whether the differences in the level of cross-reactive serum IgG antibodies were associated with differences in antigen binding strength as previously reported for human monoclonal antibodies^26,36^, we performed NaSCN-based avidity ELISAs (Fig. 2D and Supplementary Fig. 2D). Consistent with the cross-reactivity data, the average avidity was comparable between the two groups at I+21 but was significantly higher at day II+7 following boosting with the SR compared with the LR immunogen. This difference in antibody quality was accompanied by more potent parasite inhibitory activity (Fig. 2E). When adjusted to the same anti-NANP IgG concentration, pooled sera from mice immunized with the SR immunogen were significantly more potent in inhibiting Pf sporozoites from traversing hepatocytes *in vitro* than pooled sera from mice immunized with the LR immunogen.

In summary, prime-boost immunization the SR immunogen elicited more potent anti-PfCSP serum IgG responses, with more cross-reactive, high-avidity antibodies, and superior parasite inhibitory activity than the LR immunogen.

### Differences in B cell clonal selection after immunization with the SR and LR immunogens

To determine whether the difference in quality of the humoral anti-PfCSP response was linked to differences in B cell clonal composition, we amplified and sequenced the paired full-length Ig heavy (*Igh*) and Ig kappa (*Igk*) and lambda (*Igl*) light chain genes of single PfCSP-reactive LN PCs and PfCSP-reactive GC B cells isolated after the prime (days I+7, I+21) and LN, spleen and bone marrow after the boost (II+7) (Supplementary Fig. 3A and Supplementary Table 1). For comparison, we sorted non-PfCSP-reactive GC B cells and PCs from the same animals and total GC B cells and PCs from mice immunized with adjuvant only (Supplementary Fig. 3B, C and Supplementary Table 1).

Sequence analysis showed that PCs carried, on average lower levels of somatic hypermutations (SHM) in their V genes than GC B cells (Fig. 3A). Nevertheless, the SHM load increased over time and from day I+21, cells from both populations were highly mutated, indicating efficient GC responses that seeded the PC compartment. Paired V segment usage analysis supported this finding (Fig. 3B). Although both immunogens induced a diverse and highly polyclonal response compared to control cells isolated from mice immunized with adjuvant alone (Supplementary Fig. 3 B), several V gene combinations were enriched and showed a strong overlap between GC B cells and PCs (Fig. 3B).

**Figure 3:**
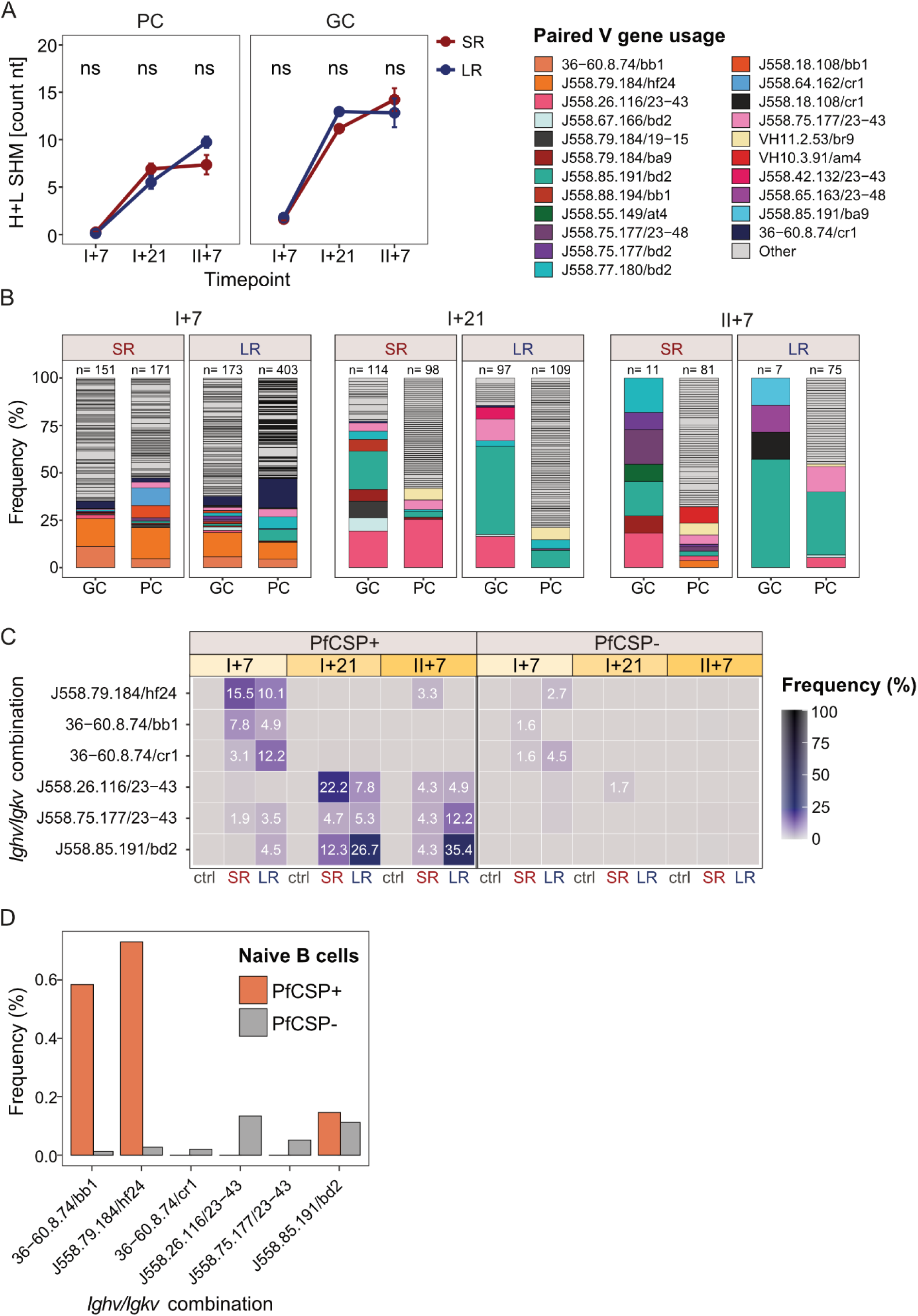
Ig gene repertoire differences following immunization with SR and LR CSP FtNPs. Paired Ig gene analysis of single B cells isolated from C57BL/6 mice. **(A–C)** PfCSP-reactive plasma cells (PCs) and GC B cells isolated from LNs after prime immunization (I+7 and I+21) or from LNs, spleen, and bone marrow (BM) after boost immunization (II+7) with SR or LR CSP FtNPs in SAS. **(A)** Mean combined heavy- and light-chain (*Ighv* and *Igkv*) somatic hypermutation (SHM) counts at the nucleotide (nt) level. Only class-switched PfCSP-reactive GC B cells (SR, *n* = 235; LR, *n* = 245) and PCs (SR, *n* = 247; LR, *n* = 473) were analyzed. Pooled data from five mice per group and time point are shown. **(B)** Usage frequencies of paired *Ighv/Igkv* gene combinations. Pooled data from five mice per group and time point are shown. Gene combinations reaching a frequency of >5% at any time point in any population are color-coded. Total numbers of analyzed sequences (*n*) per group and time point are indicated. **(C)** Usage frequencies of the top three paired *Ighv/Igkv* gene combinations identified at each time point among PfCSP-reactive (PfCSP⁺; *n* = 1,534) and non-reactive (PfCSP⁻; *n* = 3,421) GC B cells and PCs. Pooled data from five mice per group and time point are shown. Frequencies >1% are indicated. **(D)** Usage frequencies of the top three paired *Ighv/Igkv* gene combinations identified in (C) among PfCSP-reactive naïve B cells isolated from mice immunized with SAS only (PfCSP⁺; *n* = 1,365) and naïve B cells isolated from non-immunized mice (PfCSP⁻; *n* = 55,545). Naive B cells were defined as unmutated, non-class-switched B cells with a non-GC phenotype (Supplementary Fig. 3D). **(A)** Arithmetic means ± SEM are indicated. Statistical differences between SR and LR were assessed using two-tailed Mann–Whitney tests on mean SHM counts per mouse (ns, not significant).

The most prominent V gene combinations, including some previously associated with PfCSP reactivity^39,40^, were detected in both immunization groups, but we observed differences in their relative frequencies and kinetics over time (Fig. 3C). On day I+7, VhJ558.79.184/Vkhf24 and Vh36-60.8.74 paired with Vkbb1 or Vkcr1 were the three most abundant gene combinations in both immunization groups (Fig. 3C). By day I+21, the response shifted strongly towards VhJ558.26.116 paired with Vk23-43 in the SR group, whereas the response in the LR group focused on VhJ558.85.191/Vkbd2, which became even more dominant after the boost. Comparison with GC B cells and PCs that did not bind the PfCSP bait confirmed the strong enrichment of these prominent early and late Ig gene combinations among PfCSP-reactive B cells (Fig. 3C).

To determine whether the difference in Ig gene usage at day I+7 versus days I+21 and II+7 was linked to differences in precursor cell frequency, we analyzed the Ig gene repertoire of 1,300 PfCSP-reactive naïve B cells isolated from mice immunized with adjuvant only (Fig. 3D, Supplementary Fig. 3D, E). Many of these cells expressed two of the early gene combinations (Vh36-60.8.74/Vkbb1 and VhJ558.79.184/Vkhf24), whereas the later pairs (VhJ558.26.116/75.177 with Vk23-43 or VhJ558.77.180/85.191 with Vkbd2) were not detected among frequent gene combinations, explaining the early dominance of Vh36-60.8.74/Vkbb1 and VhJ558.79.184/Vkhf24 at day I+7 by their higher prevalence in the naïve anti-PfCSP repertoire. Of note, none of the early or late gene combinations were detected at high frequency among 55,000 naïve B cells not enriched for PfCSP-reactivity, demonstrating that these gene combinations are overall rare in the naïve C57BL/6 repertoire (Fig. 3D; Supplementary Fig. 3D, F).

In summary, the clonal composition of the response changed early after the prime (I+7) and showed differences between both immunization groups at the later time points (I+21, II+7).

### The SR immunogen promotes the selection and maturation of high affinity cross-reactive B cells

To assess whether the differences in V gene usage and the dynamic of the response between the two immunization groups were linked to differences in antibody reactivity or epitope specificity, we cloned and expressed the paired *Igh* and *Igk* genes from a diverse set of 220 selected PfCSP-reactive GC B cells and PCs from both immunization groups isolated at all three sampling timepoints (Fig. 4). The selected cells encompassed the enriched V gene combinations and included a few non-bait-reactive PCs, mostly from BM expressing these genes (Fig. 3B and C). The resulting monoclonal antibodies (mAbs) were screened for PfCSP reactivity by ELISA (Fig. 4; Supplementary Fig. 4, Supplementary Table 2). Approximately two thirds of the recombinant mAbs (67%, 147/220) from both immunization groups (SR: 61/104, LR:86/116) showed PfCSP reactivity (Fig. 4A, Supplementary Table 2). Among these were weakly reactive mAbs cloned from early B cells (I+7) (Supplementary Fig. 4B, Supplementary Table 2). As expected, compared to I+7, the frequency of strongly PfCSP-reactive antibodies was higher among B cells isolated at I+21 and II+7 and paralleled the accumulation of SHM, suggesting that the cells had undergone affinity maturation (Fig. 4A and B). To further distinguish between repeat- and junction-specific or cross-reactive mAbs, we measured binding to peptides covering the NANP repeat or junction motifs (Fig. 4C, Supplementary Fig. 4C, Supplementary Table 2). Junction-specific mAbs were rare and originated mostly from B cells isolated at I+7 (Fig. 4D, Supplementary Fig. 4D), explaining why they were almost exclusively encoded by V gene combinations that dominated the early response (Fig. 3C; Fig. 4E). In contrast, cross-reactive and repeat-specific mAbs were detected across all time points (Fig. 4D, Supplementary Fig. 4D). These antibodies differed in their Ig gene usage and HCDR3 length (Fig. 4E-G). While cross-reactive antibodies were characterized by usage of Vk23-43 or closely related Vk23-48, primarily in combination with VhJ558.75.177 or VhJ558.26.116 and 10 aa-long HCDR3s, most repeat-specific antibodies used Vkbd-2 paired with VhJ558.85.191 or VhJ558.77.180 and showed 5 aa-long HCDR3s (Fig. 4E-G). According to their binding profiles, mutated compared to unmutated Vk23-43 and Vkbd2 antibodies showed, on average, higher repeat and junction or repeat only reactivity, respectively (Fig. 4H). While these findings illustrated the role of somatic mutations for improved antigen-binding, the limited sensitivity of the ELISAs did not allow us to determine whether cross-reactive and repeat-specific antibodies differed in their absolute antigen binding-strength. To address this question, we measured the affinity of mutated 23-43 and bd2 antibodies to PfCSP and the repeat by surface plasmon resonance (SPR, Fig. 4I and J). Like human cross-reactive anti-PfCSP antibodies^26,36^, the cross-reactive Vk23-43 mAbs exhibited significantly higher affinities and better parasite inhibitory activity than the repeat-reactive Vkbd2 mAbs (Fig 4I-K).

**Figure 4.**
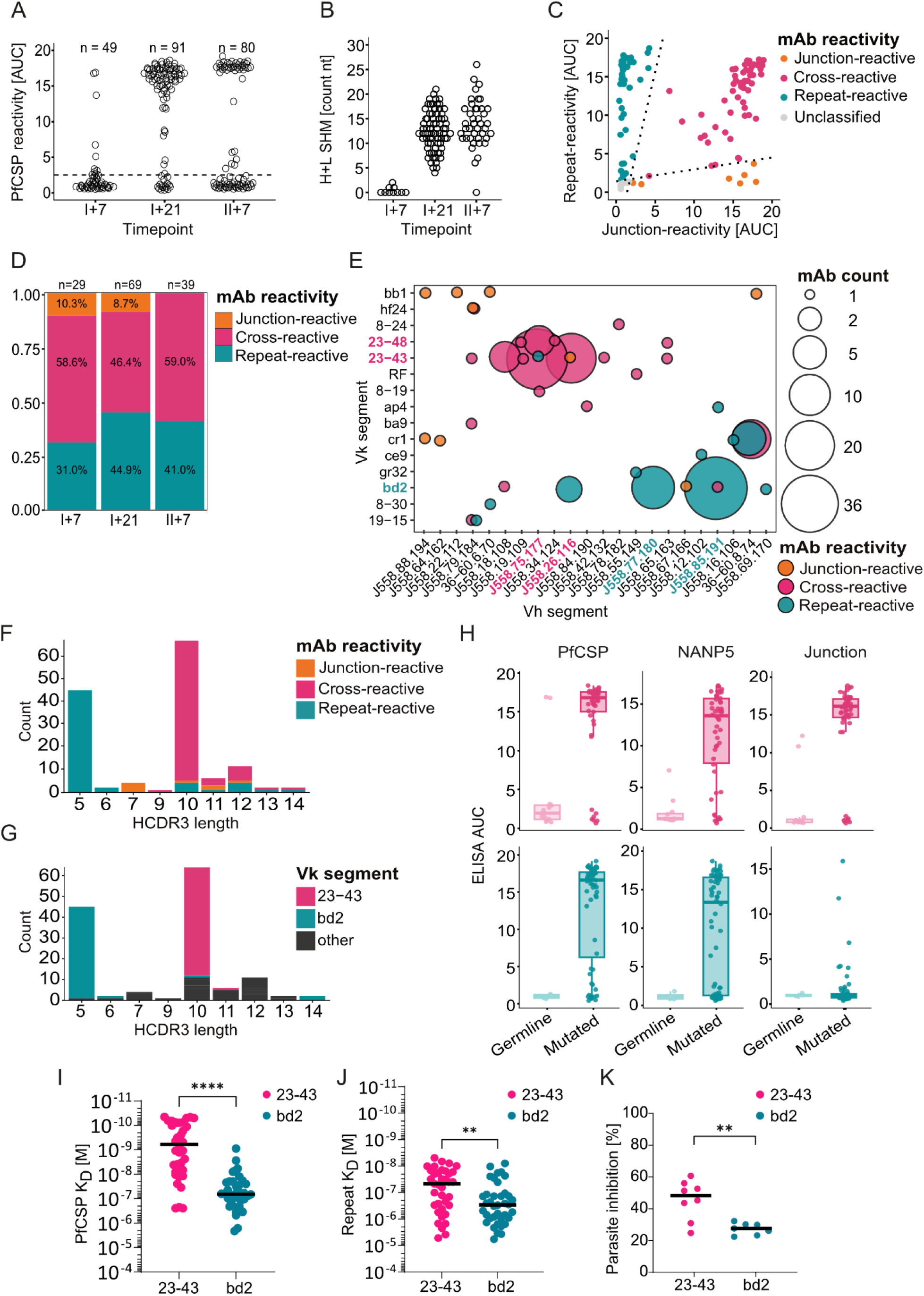
Cross-reactive and repeat-reactive mAbs differ in their Ig gene features and functional properties. Recombinant monoclonal antibodies (mAbs; *n* = 220) were generated from single GC B cells and plasma cells (PCs) isolated at I+7, I+21, or II+7 after immunization with SR (*n* = 104 mAbs) or LR (*n* = 116 mAbs) CSP FtNPs. **(A)** PfCSP reactivity measured by ELISA. Area under the curve (AUC) values are shown. The dashed line indicates the threshold for reactivity. Data represent one of two independent experiments. **(B and C)** PfCSP-reactive mAbs (*n* = 147), as defined in (A). **(B)** Combined heavy- and light-chain (*Ighv* and *Igkv* or *Iglv*) somatic hypermutation (SHM) counts at the nucleotide (nt) level. **(C)** ELISA reactivity to PfCSP repeat (NANP5) and junction (GKQPADGNPDPNANPNVDPNANP) peptides. AUC values are shown, and mAbs were classified into the indicated reactivity profiles. Data represent one of two independent experiments. **(D–G)** Of the 147 PfCSP-reactive mAbs shown in (A), 137 were classified as junction-specific, repeat-specific, or cross-reactive based on their peptide-binding profiles in (C) and included in the subsequent analyses. The remaining 10 mAbs were unclassified and excluded. **(D)** Relative distribution of mAb reactivity profiles at the indicated time points. **(E)** Paired *Ighv–Igkv* gene usage. **(F, G)** HCDR3 amino acid (aa) lengths. **(H)** ELISA reactivity (AUC) of Vk23-43 (top; n = 62) and Vkbd2 (bottom n = 64) antibodies against p126, NANP5, and nJunc1, with SR and LR groups pooled. Unmutated antibodies lack SHM in heavy and light chains, whereas mutated antibodies carry at least one mutation. Each dot represents one antibody. **(I and J)** PfCSP **(I)** and NANP5 repeat **(J)** affinities (K_D) of Vκ23-43 (*n* = 37) and Vκbd2 (*n* = 38) mAbs measured by SPR. Data from one experiment are shown. Statistically significant differences were calculated by two-tailed Mann–Whitney test (**p < 0.01; ****p < 0.0001). **(K)** Parasite inhibitory activity of selected Vκ23-43 (*n* = 8) and Vκbd2 (*n* = 7) mAbs cloned from B cells isolated at II+7, as determined by Pf sporozoite hepatocyte traversal assay (1.25 μg/mL). The mean of three independent traversal experiments is shown. Statistically significant differences were calculated by two-tailed Mann–Whitney test (**P < 0.01; ****P < 0.0001).

In summary, we identified Ig gene features that were strongly associated with preferential antibody binding to the repeat or junction as well as with cross-reactivity to both regions and showed that antibody cross-reactivity is associated with higher affinity and parasite inhibitory activity than mAbs with repeat specificity.

### Cross-reactive and repeat-specific antibodies differ in their binding modes

To understand the molecular basis in antigen recognition of cross-reactive and repeat-specific antibodies, we selected three representative mAbs with prototypic Ig gene features for structural analyses of their Fab fragments bound to their cognate junction or repeat epitopes (Fig. 5). The cross-reactive VhJ558.26.116/Vk23-43 mAb 4136 with a 10aa long HCDR3 was derived from a PfCSP-reactive IgG class-switched mutated LN PC isolated at day I+21 after immunization with the SR immunogen, whereas the repeat specific VhJ558.77.180/Vkbd2 mAb 1379 and VhJ558.85.191/Vkbd2 mAb 1384 with 5aa long HCDR3s originated from a mutated IgG-positive PfCSP-reactive LN PC and GC B cell, respectively, both isolated at day I+21 after immunization with the LR immunogen (Supplementary Table 2). Co-crystal structures of mAb 4136 with a peptide covering the PfCSP junction (Njunc1: GKQPADGNPDPNANPNVDPNANP) and of mAbs 1379 and 1384 with a peptide comprising five NANP motifs (NANP5) were successfully obtained at a resolution of 2.8, 2.2, and 1.5 Å, respectively (Supplementary Table 3).

**Figure 5.**
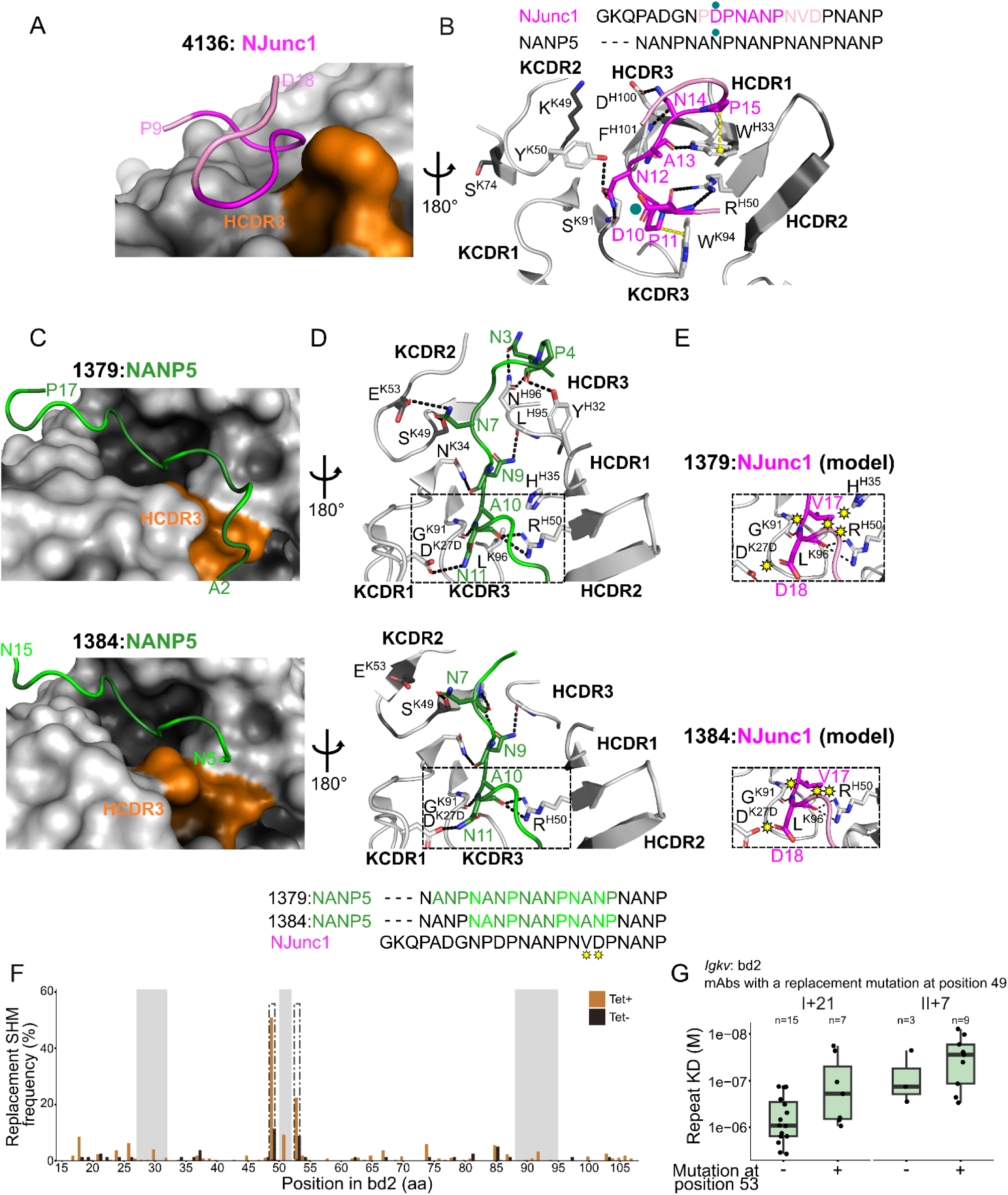
Structural basis for epitope specificity of mAbs. **(A,B)** Crystal structure for 4136 Fab:N-Junc-1 shown as surface representation with HCDR3 highlighted in orange **(A)** and as cartoon representation with intermolecular interactions represented with black (hydrogen bonding) and yellow (pi-pi interactions) lines **(B)**. A comparison between the sequences of N-Junc-1 and NANP_5_ is given, with a blue dot both in the sequence and the cartoon representation indicating the difference in residue at the binding interface, showing that there is no resulting clash. **(C, D)** Crystal structures for 1379 Fab:NANP_5_ (top) and 1384 Fab:NANP_5_ (bottom), both shown as surface representation with HCDR3 highlighted in orange **(C)** and as cartoon representation with intermolecular interactions represented with black (hydrogen bonding) **(D)**. **(E)** A cartoon representation for a mutated model with the N-Junc-1 epitope is given, with steric clashes indicated with yellow stars. This is also shown in a sequence comparison between the epitopes of the structures and N-Junc-1.**(F)** Replacement SHM frequencies at a.a positions within the Vkbd2 light chain among PfCSP-reactive (Tet+) and non-reactive (Tet-) GC B cells and PCs. GC and PC populations, immunization groups, and timepoints (I+7, I+21, and II+7) were pooled. Gray shaded areas indicate CDRs, and dashed boxes highlight Kabat positions 49 and 53. **(G)** NANP5 affinity of bd2 monoclonal antibodies carrying the Igk Y49S mutation, with or without an additional mutation at position L53. Antibodies were isolated at I+21 and II+7 from SR and LR immunized mice. Lower KD values indicate higher affinity. Affinities were determined by SPR.

The PfCSP junction formed a curved shape when bound by the cross-reactive mAb 4136 presumably due to the compact secondary structure of the long HCDR3 preventing an outstretching of the peptide (Fig. 5A). In this structure, the amino acids shared between the minor and major repeats formed the center of the bound peptide (Fig. 5B). The peptide binding was mediated by pi-pi interactions involving the somatically mutated W^K94^ and germline-encoded W^H33^ residues. These features of the binding mode together with the positional interactions of amino acid residues that did not cause steric hindrance or electrostatic repulsion with either the junction or the NANP5 peptide explain the cross-reactivity of mAb 4136, which bound both peptides with similar dissociation constants (junction: 1.11 × 10⁻⁸ M, NANP5: 1.51 × 10⁻⁸ M).

In contrast to the curved peptide binding mode of mAb 4136, the repeat specific mAbs 1379 and 1384 both bound the NANP_5_ peptide with the epitope outstretched (Fig. 5C). The small 5 aa long HCDR3 facilitates this extended interaction surface. The binding was characterized by various hydrogen bonds between mutated and germline-encoded residues at positions D^K27,^ S^K49^, E^K53^ and G^K91^ (Fig. 5D). When modelling the junction peptide in the binding groove, we found steric repulsion for peptide residues V and D, explaining the repeat specificity of these antibodies (Fig. 5E). The mutated Igk residue Y49S contacted the peptide through polar interactions in both antibodies. This residue was strongly enriched among PfCSP-reactive compared to non-reactive PC and GC B cells over time (Fig. 5F, Supplementary Fig. 5A-D) and contributed to improved affinities particularly in association with mutations at position 53 (Fig. 5G).

In summary, the data provide insights into the structure-function relationship of prototypic repeat-specific and cross-reactive mAbs with selected gene features including *Ighv*/*Igkv* gene usage, HCDR3 length, and SHM patterns associated with affinity improvements, particularly in the Vkbd2 chains of anti-repeat antibodies.

### Inefficient affinity maturation after immunization with the LR immunogen

The structural insights along with the strong linkage between Ig gene features, particularly *Igkv* gene usage, and functional differences in antibody reactivity and parasite inhibitory activity prompted us to perform deeper Ig gene repertoire analyses (Fig. 6A and B). B cells expressing Vk23-43/Vk23-48 or Vkbd2 gene combinations contributed a large fraction of the entire repertoire of PfCSP-reactive GC B cells and PCs (Fig. 6A). This analysis illustrates the difference in clonal composition between the immunization groups with high frequency of Vk23-43/Vk23-48 combinations associated with antibody cross-reactivity in mice immunized with the SR and dominance of Vkbd2 combinations associated with repeat reactivity after immunization with the LR (Fig. 4E).

**Figure 6.**
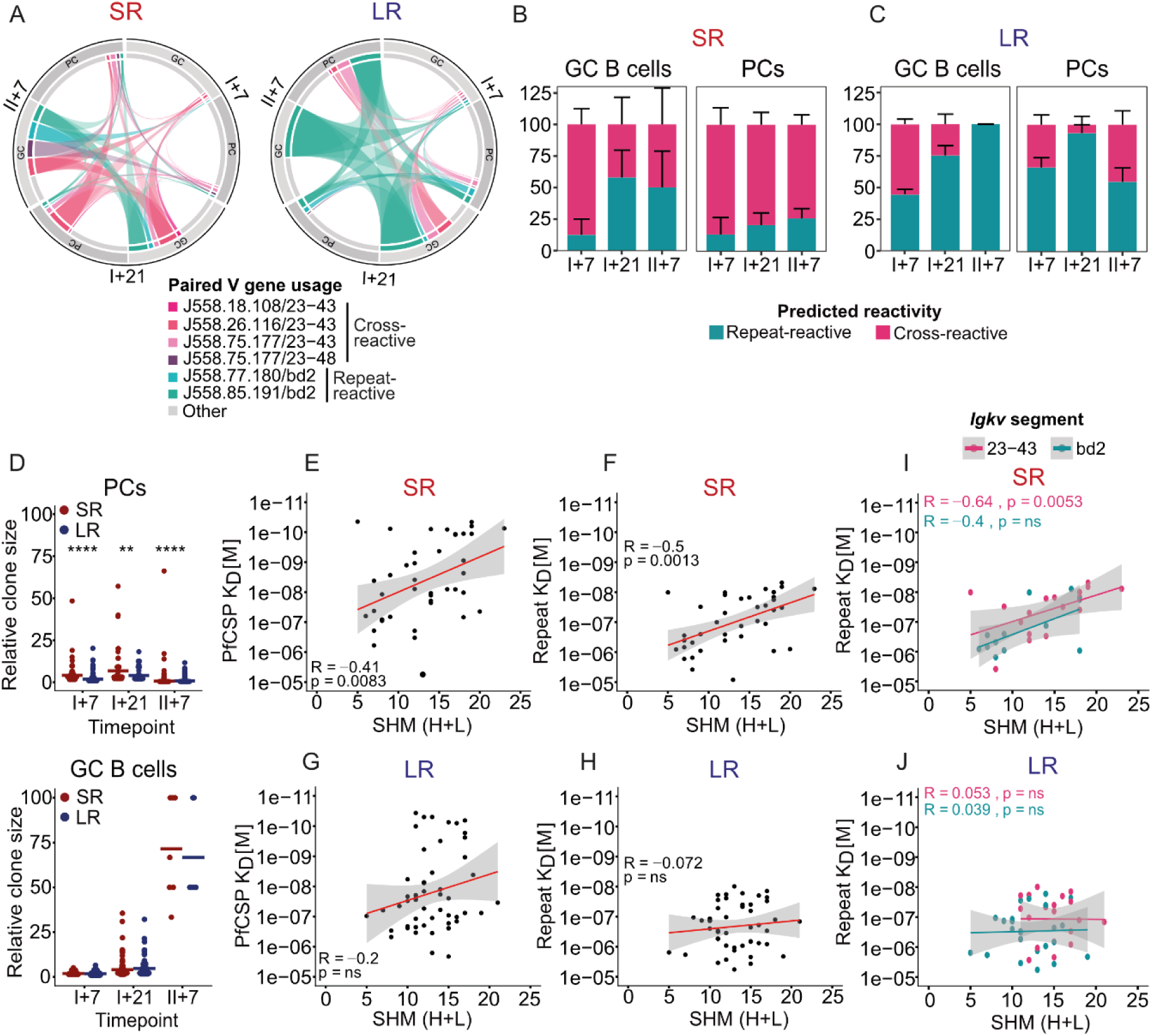
Limited affinity maturation after LR immunization. **(A-C)** Frequencies of the indicated paired *Ighv/Igkv* gene combinations associated with PfCSP cross-reactivity or repeat reactivity, as defined in Figure 4, among total PfCSP-reactive GC B cells and plasma cells (PCs) isolated at the indicated time points from mice immunized with SR or LR CSP FtNPs **(A)** Gene combinations reaching a frequency of >10% at any time point or in any population are shown in color. **(B-C)** Frequencies of GC B cells and PCs expressing gene combinations associated with PfCSP cross-reactivity (pink) or repeat reactivity (green), as defined in (A) from SR **(B)** or LR **(C)** immunized mice. **(D)** Relative clonal size of PfCSP-reactive PCs **(top)** and GC B-cells **(bottom)**, calculated as the number of cells belonging to one clone per 100 total sequences from the respective compartment per mouse. Clones are defined by identical Ighv and Igkv usage and 90% HCDR3 similarity. Each symbol represents one unique clone. Horizontal bars indicate the mean relative clone size. Pooled data of 5 mice per group and timepoint are shown. **(E-H)** Relationship between combined heavy- and light-chain somatic hypermutation (SHM H+L) counts and PfCSP (E, G) and NANP5 (F, H) affinity (K_D), measured by SPR, for monoclonal antibodies isolated from mice immunized with SR **(top)** or LR **(bottom)** CSP FtNPs. **(I, J)** Correlation between combined heavy- and light-chain SHM counts and NANP5 affinity (K_D), measured by SPR, for cross-reactive Vk23-43 and repeat-reactive Vkbd2 monoclonal antibodies isolated from mice immunized with SR **(I)** or LR **(J)** CSP FtNPs at I+21 and II+7.

To determine the cellular origin of these repertoire differences, we compared the relative frequencies of Vk23-43/23-48 and Vkbd2 expressing B cells among GC B cells and PCs of SR and LR immunized mice (Fig. 6B and C; Fig. 4E). After SR immunization, Vk23-43/23-48 B cells dominated the early (I+7) GC and the PC response at all time points, but not the late GC response (I+21. II+7) with equal numbers of Vkbd2 cells (Fig. 6B). In contrast, Vkbd2 cells dominated the response after LR immunization, despite a balanced representation of Vk23-43/48 and Vkbd B cells in the early GC response (Fig. 6C). The difference in clonal composition was accompanied by differences in PC but not GC clone size with larger clones across all timepoints after immunization with the SR compared to the LR immunogen (Fig. 6D).

PC clone size has been linked to better GC reaction outcomes^41^ and together with the difference in antibody affinity between Vk23-43 and Vkbd2 antibodies and usage frequency suggested differences in affinity maturation and the selection of GC B cells into the PC compartment between the two immunization groups. We therefore analyzed to what degree the affinity of antibodies obtained from cells responding to immunization with the SR or LR PfCSP FtNP correlated with their SHM load. A strong correlation was observed for mAbs cloned from SR but not from LR immunized mice (Fig. 6E and G), even when focusing on NANP affinity (Fig. 6F and H).

To determine whether these differences were associated with differences in epitope specificity, we analyzed the cross-reactive Vk23-43 and repeat-specific Vkbd2 antibodies from both immunization groups separately (Fig. 6I and J). Vk23-43 antibodies from SR immunized mice showed a clear correlation between their total V gene SHM load and their affinity (Fig. 6I). Vkbd2 antibodies followed a similar trend, although their numbers were low. In contrast, no clear correlation between SHM load and affinity was apparent for either the dominant Vkbd2 or Vk23-43 antibodies from LR-immunized mice (Fig. 6J).

In summary, the data show differences in affinity maturation and the selection of GC derived PCs. The LR immunogen induced repeat-focused responses associated with a high frequency of Vkbd2 expressing PCs, which showed no clear relationship between SHM load and affinity and relatively low affinity, in contrast to cells expressing high-affinity cross-reactive antibodies that dominate the PC response induced by the SR immunogen.

## DISCUSSION

Our study shows that high intramolecular epitope valency comparable to that in the available malaria vaccines negatively affects B cell affinity maturation and the quality of B cell responses to PfCSP. By lowering the number of repeating NANP epitopes, we were able to overcome these limitations and induce humoral responses associated with better parasite inhibitory activity.

The finding that high numbers of NANP motifs, as present in the LR PfCSP FtNP, drive strong B cell activation and early plasmablast differentiation despite inducing robust PADRE-specific T cell response^29,37^, GC formation, and affinity maturation, suggests that intramolecular valency plays a dominant role in shaping the quality of B cell responses beyond classical TI-2 antigens. The high conformational flexibility of the PfCSP repeat and junction regions^11,42^, reminiscent of the structural properties of many polysaccharides, may contribute to this effect. Longer repeat regions have also been linked to reduced B cell memory formation, indication that the structural features that enhance B cell activation may simultaneously limit the generation of durable protective responses^43^.

Compared to immunization with the SR PfCSP FtNP, the resulting benefit in magnitude of the humoral response induced by immunization with the LR PfCSP FtNP appears to be minimal compared to the negative impact on antibody quality since higher titers were observed only transiently and limited to the early response after the prime when the overall serum IgG level was still low. Although even low concentrations of polyclonal serum antibodies can shape the specificity and diversity of B cell responses through epitope masking^44–46^, the higher I+7 anti-PfCSP serum IgG levels elicited by the LR PfCSP FtNP did not alter the dominance of the anti-NANP response, as evidenced by the continued strong selection of Vkbd2-expressing B cells. Additional immunizations resulting in higher serum antibody titers and affinity maturation may be necessary to detect the antibody feedback effects, as previously reported^47^.

Our data is in line with studies in humans and mice with human Ig gene repertoire showing that cross-reactivity of anti-PfCSP antibodies with the repeat and junction is associated with higher affinity and parasite inhibitory activity compared to repeat-specific antibodies^26,36^. In contrast to human anti-PfCSP repeat mAbs with often characteristic VH chain usage, particularly VH3-33^23,38,48^, the mouse antibodies studied here are prominently characterized by their Vk usage. Our data show that Vk23-43 and Vkbd2 usage serve as biomarkers for antibody cross-reactivity and repeat-specificity, respectively, with potential utility for evaluating qualitative differences in anti-PfCSP vaccine responses in this model, particularly when combined with paired Vh usage information.

Lowering the intramolecular antigen valency to only five NANP motifs prolonged the GC reaction induced by the prime and strongly impacted the composition of the PC compartment. The higher affinity and parasite-inhibitory activity of the antibodies produced by these cells suggests that reducing the repeat valency increases the stringency of GC selection for repeat and cross-reactive B cells, potentially because antigen capture might become more dependent on the quality of individual or at least fewer binding interactions^49–51^. The lack of correlation between the accumulation of somatic mutations and antibody affinity for B cells participating in the response to the LR compared to B cells responding to immunization with the SR supports this explanation. The inefficiency in affinity maturation after immunization with the LR seems to affect not just the repeat-specific Vkbd2 B cells likely because the Vk23-43 B cells also bind to NANP motifs and explains previous reports demonstrating that reducing the repeat length is associated with better protection from parasite challenge^27,28,39^. Nevertheless, cross-reactive Vk23-43 B cells accumulate in the PC compartment after boosting with the LR, suggesting that they may outcompete repeat-specific Vkbd2 B cells, likely due to their higher affinity. The fact that the Vkbd2 cells accumulate two characteristic affinity-increasing VH mutations early during the response demonstrates that affinity maturation per se is not defective under these conditions. Instead, the data may indicate that the cells responding to immunization with the LR PfCSP FtNP reach an early affinity ceiling^16,49,50^. Not mutually exclusive, mutations that further improve binding to the repeat may be rare, potentially limiting the development and selection of high-affinity repeat B cells in the presence of competing cross-reactive Vk23-43/23-48 B cells.

Elegant mouse and human Ig transgenic models have been used to study PfCSP vaccine responses^29,31,33,35,36,47^. In contrast, we performed our studies in wildtype mice enabling us to determine the impact of intramolecular epitope valency in the context of an unperturbed B cell repertoire with naturally diverse BCR binding strengths. Use of this model revealed that the junction is immunogenic and equally accessible in both immunogens independent of the repeat length. Despite their numerical advantage in the naïve repertoire and participation in GC reactions, junction-specific B cells that dominated the early response, were consistently outcompeted over time, likely because they bind the immunogens with lower effective valency than the repeat-specific or cross-reactive clones that dominate the later response to the SR or LR PfCSP FtNP, respectively. Similar observations have been made in controlled human malaria infection trials of live NF54 sporozoites with even higher PfCSP intramolecular valency (NANP38) and more doses, suggesting that additional boost immunizations will be unable to overcome the limitations associated with high numbers of NANP motifs and may even exacerbate the negative impact^48,52^. Although we did not directly measure antigen acquisition, competition for T cell help, or selection dynamics within individual GCs, these findings illustrate how intramolecular antigen valency can help overcome numerical disadvantages of naïve B cell clones, suggesting a more general mechanism by which B cells targeting repetitive motifs progressively outcompete clones specific for monovalent epitopes within the same antigen, even when antigen-valency is high through presentation on nanoparticles^39^.

Our findings are particularly relevant for the development of an improved PfCSP-based subunit vaccine and predict that limiting the number of NANP repeats may improve the quality of the humoral response through improved affinity maturation compared to RTS,S/AS01 and R21/MM. However, immunization studies in mice are not predictive of vaccine responses in humans, especially not for pre-exposed individuals living in malaria endemic regions. Differences in precursor frequencies, Ig gene usage, and prior antigen exposure may substantially influence clonal selection in humans. Consequently, the extent to which the affinity ceiling operates in human vaccination remains to be determined.

More broadly, our results identify intramolecular valency as an important parameter in vaccine design. High valency may come at the cost of affinity maturation and potentially also the durability of the response. Optimizing this balance may improve vaccines against PfCSP and other multivalent antigens such as polysaccharides, including conjugated polysaccharides, which induce T cell dependent B cell responses just like the PfCSP FtNPs.

### Limitations of the study

We and others have previously shown that homotypic Fab-Fab interactions mediated by selected somatic mutations in human anti-repeat antibodies increase B cell activation induced by BCR binding to multivalent NANP motifs^38,40,53^. Although our structural analysis did not provide evidence of such interactions, we cannot exclude the possibility that the antibodies studied here employ similar mechanisms, particularly the Vkbd2 antibodies induced by immunization with the LR PfCSP FtNP. If present, such interactions could enhance avidity while reducing selective pressure for further affinity maturation. Because the antibodies analyzed structurally here were isolated after priming, additional boosting may be required for the antibodies to boost homotypic affinity maturation and to reveal these effects.

We have not performed a titration study to assess whether five NANP motifs, which enable binding of two Fab fragments and mediate strong B cell activation as shown in our *in vitro* and in vivo experiments, represent an optimal repeat length as previously suggested ^28,29^. However, reducing the number of NANP repeats much further may limit the ability of the particle to cross-link BCRs and would likely limit the clonality and magnitude of the response. ^30,54^ Limiting the number of B cells that will initially be recruited will likely lower the chance of acquiring and selecting beneficial mutations, especially in the prime-boost only immunization setting preferred for malaria vaccines^55–58^. An optimal balance likely exists between efficient B cell recruitment and affinity-dependent GC selection^3^.

## RESOURCE AVAILABILITY

### Lead contact

Further information and requests for reagents and resources should be directed to and will be fulfilled by the lead contact, Hedda Wardemann.

### Materials availability

All unique/stable reagents generated in this study are available from the lead contact upon a reasonable request with a completed materials transfer agreement.

### Data and code availability

The raw sequence data has been deposited in Zenodo and are publicly available as of the date of publication. Accession numbers are listed in the key resources table. Any additional information required to reanalyze the data reported in this paper is available from the lead contact upon request.

## ACKNOWLEDGMENTS

The authors thank M. Stoll (DKFZ) and H. Gordon, C. Kreschel, L. Spohr, M. Andres, D. Eyermann (MPIIB) for technical assistance and P. Sehr (Chemical Biology Core Facility, EMBL, Molecular Profiling & Screening Core Facility, DKFZ) for performing SPR measurements. The authors acknowledge Dr. I. Wahl and Dr. H. van Dijk for data processing. The authors are grateful to Dr. Rajagopal Murugan (Leiden University Medical Center) and H. Feuerstein (DKFZ) for their critical evaluation of the manuscript. The authors thanks Alina Bossert for her support with the graphical abstract. This work was supported by the Gates Foundation (OPP1179906/INV-008866; J.P.J, H.W. and E.A.L., INV-080629; H.W.) and the Canada Research Chair program (J.P.J.). Biophysical instruments were accessed at the Structural and Biophysical Core Facility, The Hospital for Sick Children, supported by the Canada Foundation for Innovation and Ontario Research Fund. Part of the research described in this paper was performed using beamline CMCF-ID at the Canadian Light Source, a national research facility of the University of Saskatchewan, which is supported by the Canada Foundation for Innovation (CFI), the Natural Sciences and Engineering Research Council (NSERC), the National Research Council (NRC), the Canadian Institutes of Health Research (CIHR), the Government of Saskatchewan, and the University of Saskatchewan.

## AUTHOR CONTRIBUTIONS

S.H. J.L. A.M. designed, conducted and supervised experimental work, analyzed and interpreted data and results, and wrote the manuscript. M.J, designed and conducted experimental work, analyzed and interpreted data and wrote the manuscript. G.C. designed and conducted experimental work and analyzed and interpreted data. A.O. designed and conducted experimental work and analyzed and interpreted data. L.L. conducted experiments, analyzed and interpreted data. O.E.O. conducted experiments, analyzed and interpreted data. K.P. conducted experiments. F.H. conducted experiments. E.T. conducted experiments. C.N. conducted experiments. Y.B. conducted experiments. E.A.L., J-P.J. acquired funding, supervised experimental work, interpreted results, and wrote the manuscript. H.W. conceived the study, acquired funding, designed and supervised experimental work, interpreted results, and wrote the manuscript.

All authors read and approved of the final manuscript.

## STAR⋆METHODS

### KEY RESOURCES TABLE

#### Animals

| **Product** | **Source** |
|---|---|
| C57BL/6J mice | Janvier Labs |
| *Anopheles coluzzii* Ngousso strain | Ref 60. |

#### Immunogens and adjuvants

| **Product** | **Source** | **Identifier** |
|---|---|---|
| Short NANP5-repeat immunogen | Jean-Philippe Julien, SickKids, Toronto, Canada | NA |
| Long NANP18.5-repeat immunogen | Jean-Philippe Julien, SickKids, Toronto, Canada | NA |
| Sigma Adjuvant System® | Sigma Aldrich Chemie GmbH | S6322-1VL |

#### Proteins and Peptides

| **Product** | **Source** | **Identifier** |
|---|---|---|
| Biotinylated NANP5- peptide | Peptide Specialty Laboratories GmbH (PSL) | NA |
| Biotinylated P126-peptide | Peptide Specialty Laboratories GmbH (PSL) | NA |
| Biotinylated Junction-peptide | Peptide Specialty Laboratories GmbH (PSL) | NA |

#### Antibodies

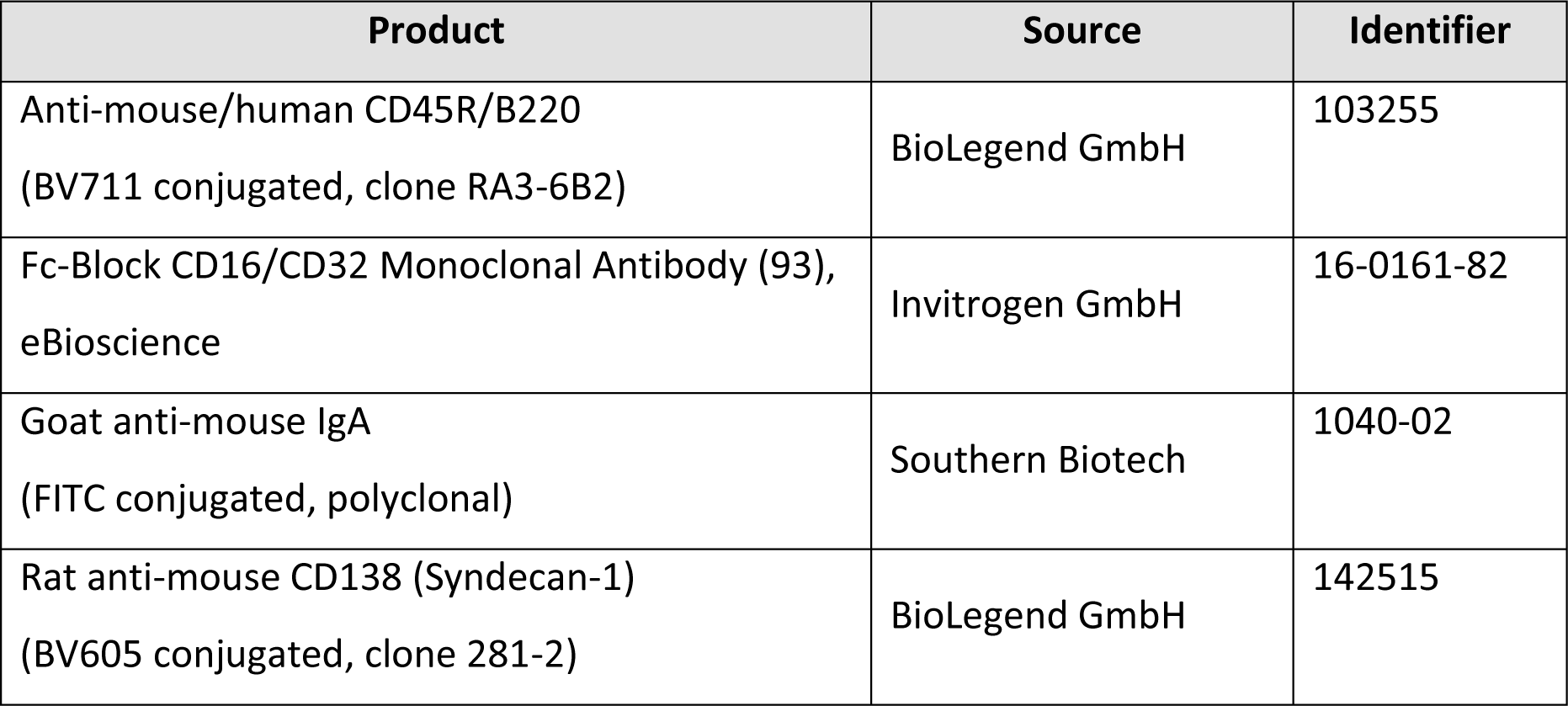

|  |  |  |
|---|---|---|
| Rat anti-mouse CD19 (Alexa Fluor800 conjugated, clone 6D5) | BioLegend GmbH | 115524 |
| Rat anti-Mouse CD267 (TACI)<br>(BV421 conjugated, clone 8F10) | BD Biosciences GmbH | 742840 |
| Rat anti-mouse CD38<br>(PECy7 conjugated, clone 90) | BioLegend GmbH | 102717 |
| Rat anti-mouse IgD<br>(APCCy7 conjugated, clone 11-26c.2a | BioLegend GmbH | 405715 |
| Rat anti-mouse IgG1<br>(BV510 conjugated, clone RMG1-1) | BioLegend GmbH | 406621 |
| Rat anti-mouse IgG2a/IgG2<br>(BV510 conjugated, clone R2-40) | BD Biosciences GmbH | 407101 |
| Rat anti-mouse IgG3<br>(BV510 conjugated, clone R40-82) | BD Biosciences GmbH | 744134 |
| Rat anti-mouse IgM<br>(BV786 conjugated, clone II/41) | BD Biosciences GmbH | 743328 |
| AffiniPure Goat Anti-Mouse IgG + IgM (H+L) | Jackson ImmunoResearch Laboratories | 115-005-068 |
| AffiniPure Goat Anti-Human IgG, Fcγ fragment specific | Jackson ImmunoResearch Laboratories | 109-005-008 |
| Peroxidase AffiniPure Goat Anti-Mouse IgM, µ chain specific | Jackson ImmunoResearch Laboratories | 115-035-075 |
| Peroxidase AffiniPure Goat Anti-Mouse IgG (H+L) | Jackson ImmunoResearch Laboratories | 115-035-146 |
| IgG1, Kappa from human myeloma plasma | Sigma Aldrich GmbH | I5154-1MG |
| BD Pharmingen™ Purified Mouse IgG1 λ Isotype Control | BD Biosciences GmbH | 553485 |

|  |  |  |
|---|---|---|
| BD Pharmingen™ Purified Mouse IgM, λ Isotype Control | BD Biosciences GmbH | 557275 |
| mGO53 (non-poly-reactive mAb) | In-house | NA |
| Cis43 | In-house | NA |
| 317 | In-house | NA |

#### Reagents for flow cytometry

| **Product** | **Source** | **Identifier** |
|---|---|---|
| 7-Aminoactinomycin D (7-AAD) | Invitrogen GmbH | A1310 |
| BD FACS™ Accudrop Beads | BD Biosciences GmbH | 345249 |
| CountBright™ Absolute Counting Beads | Invitrogen GmbH | C36950 |
| Indo-1, AM, cell permeant | Molecular Probes | I1226 |
| Streptavidin-APC | Agilent Technologies | PJ27S-1 |
| Streptavidin-RPE | Agilent Technologies | PJRS25-1 |
| UltraComp eBeads™ Compensation Beads | Invitrogen GmbH | 01-2222-41 |

#### Plasmids for expression-cloning

| **Product** | **Source** | **Identifier** |
|---|---|---|
| Abvec2.0 IgHG1 | Addgene | 80795 |
| Abvec2.1 IgLC2-MscI | Addgene | 80797 |
| Abvec1.1 IgkC | Addgene | 80796 |

#### Nucleic acids and nucleotides

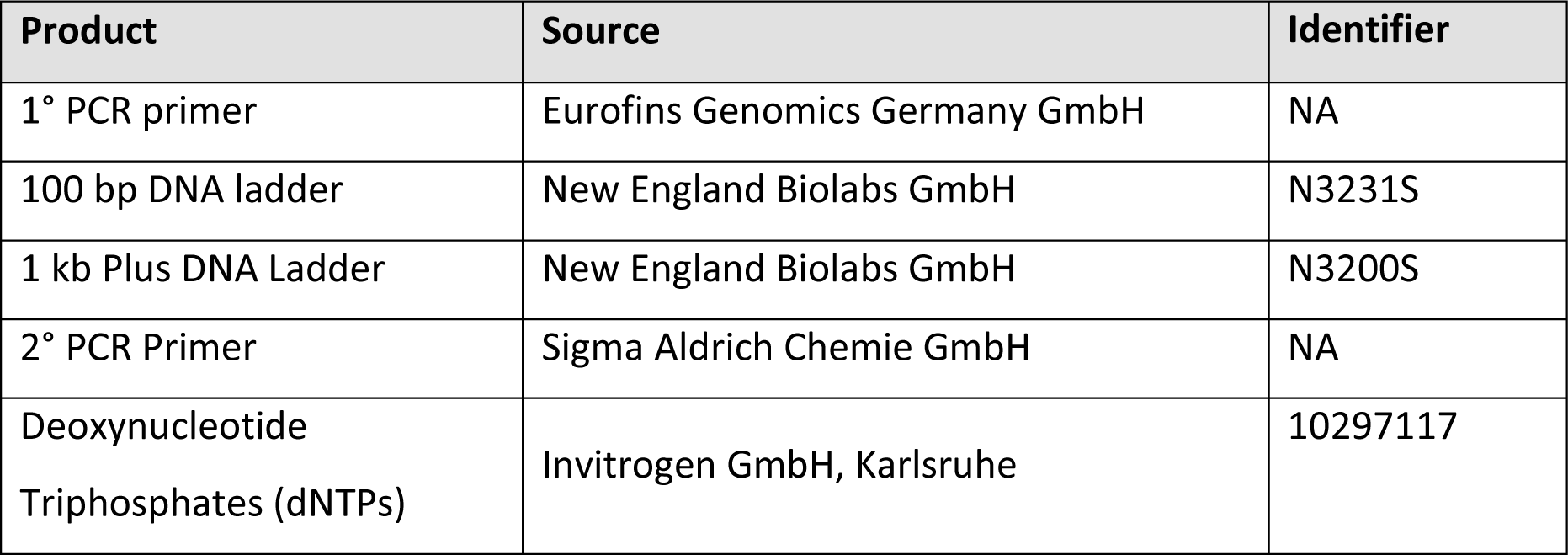

|  |  |  |
|---|---|---|
| Oligonucleotides | Eurofins Genomics Germany GmbH | NA |
| Random Hexamer Primers | Roche Diagnostics GmbH | 11034731001 |

#### Cells and cell culture medium

| **Product** | **Source** | **Identifier** |
|---|---|---|
| Expi™ 293 Expression media | Thermo Fisher Scientific Inc. | A1435102 |
| Gibco™ RPMI 1640 | Thermo Fisher Scientific Inc. | 52400025 |
| Iscove’s Modified Dulbecco Medium (IMDM) | Thermo Fisher Scientific Inc. | 12440061 |
| SOC outgrowth medium | New England Biolabs GmbH | B9020S |
| TKO pre B-cells | Ref. 59 | NA |
| Human O+ red blood cells | Haema, Berlin | NA |
| Expi293F | Thermo Fisher Scientific Inc. | A14527 |
| MEM, HEPES, GlutaMAX™ Supplement | Thermo Fisher Scientific Inc. | 42360024 |
| Ham's F-12 Nutrient Mix | Thermo Fisher Scientific Inc. | 21765029 |
| *P.falciparum* (NF54 strain) | Prof. Robert Sauerwein | NA |
| HC-04 cells | www.beiresources.org | MRA-975 |
| NEB® 5-alpha Competent *E. coli* | New England Biolabs GmbH | C2987P |

#### Critical commercial assays

| **Product** | **Source** | **Identifier** |
|---|---|---|
| KAPA Library Quant Kit | Roche Diagnostics GmbH | 07960140001 |
| Human antibody capture kit | Cytiva | BR100839 |
| RNeasy Mini Kit | Qiagen AG | 74104 |
| SuperScript IV First-Strand Synthesis System | Invitrogen GmbH | 18091050 |
| TruSeq DNA Single Indexes Set A | Illumina | 20015960 |
| TruSeq DNA UD Indexes | Illumina | 20040870 |
| TruSeq Nano DNA LT Library Prep Kit | Illumina | 20015964 |

#### Buffers and reagents

| **Product** | **Source** |  |
|---|---|---|
| ABTS buffer | 0.1 M citric acid, 0.2 M disodium phosphate, 1 ABTS tablet/91 mL ABTS Buffer | NA |
| ELISA blocking buffer | 0.05 % (v/v) Tween®20, 1 mM EDTA in 1 x PBS | NA |
| ELISA washing buffer | 0.05 % (v/v) Tween®20 in 1 x PBS | NA |
| FACS buffer | 2 % FBS in 1 x PBS | NA |
| 2,2′-Azino-bis(3-ethylbenzothiazoline-6-sulfonic acid) diammonium salt | Sigma Aldrich | A1888-1G |
| 8 M Sodium thiocyanate solution (NaSCN) | Sigma Aldrich | 80518-100ml |
| ABTS® Peroxidase Stop Solution Kit (5 x) | SeraCare | 5150-0018 |
| Bovine serum albumin fraction V (BSA) (≥ 98 %) | Carl Roth GmbH | 8076.5 |
| C57BL6 naïve serum pool | Innovative Reserach | IGMSC57SER |
| Dextran, Tetramethylrhodamine, 10,000 MW, Lysine Fixable (fluoro-Ruby) | Invitrogen | D1817 |
| GIBCO™ Fetal Bovine Serum (FBS) | Life Technologies GmbH | A5209501 |
| Heat inactivated Bovine serum | Thermo Fisher Scientific Inc. | A5256801 |
| Hydrogen peroxide solution (H2O2), 30 % | AppliChem | A1134.0250 |
| Human A+ serum | Haema, Berlin | NA |

|  |  |  |
|---|---|---|
| Pluronic F-127 (10% Solution in Water) | Invitrogen | P6866 |

#### Consumables and Instruments

| **Product** | **Source** |  |
|---|---|---|
| 40 µm Cell Strainer, nylon | Corning Inc. | 431750 |
| 96U dilution plate, untreated | Thermo Fisher Scientific Inc. | 268152 |
| 96-well semi-skirted PCR plate | 4titude (Azenta Life Sciences) | 4ti-0760 |
| Amicon® Ultra-0.5 Centrifugal Filter Unit, 50k | Merck-Millipore | UFC505024 |
| Assay Platte 384-well, high binding | Corning Inc. | 3700 |
| Heracell 150i Tri-gas incubator | Thermo Fisher Scientific | 51026332 |
| Sensor Chip CM5 | Cytiva | BR100530 |
| CryoTube™ Vials, 1.8 mL | Thermo Fisher Scientific Inc. | 377267 |
| Microvette® 200 Z-Gel | Sarstedt AG | 20.1291 |
| Midi feeder | Glass Instruments | NA |
| Biacore T200 | GE Healthcare Life Sciences | 28975001 |
| Counting chamber Malassez | Carl Roth Gmb. | KHY1.1 |
| BD FACSAria™ III | BD Biosciences GmbH | Special order instrument |
| BD Symphony A5 | BD Biosciences GmbH | Special order instrument |
| BD LSR Fortessa | BD Biosciences GmbH | Special order instrument |
| Freezing container CoolCell™ FTS30 | Corning Inc. | 432006 |
| StrepTrap™ HP | Cytiva | 10298754 |
| Superose<sup>®</sup> 6 Increase 10/300 GL | Cytiva | GE29-0915-96 |

#### Software and Webtools

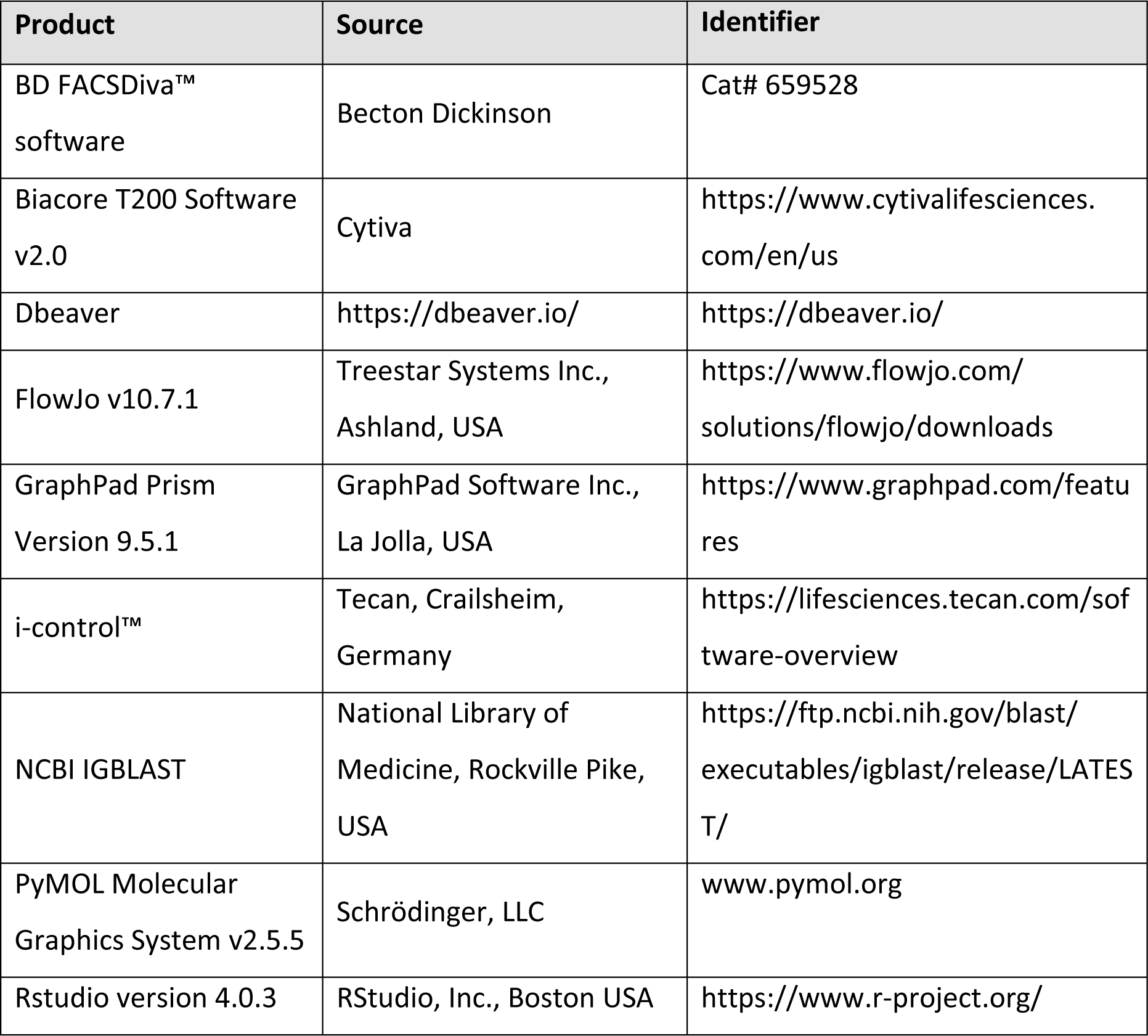

#### Deposited data

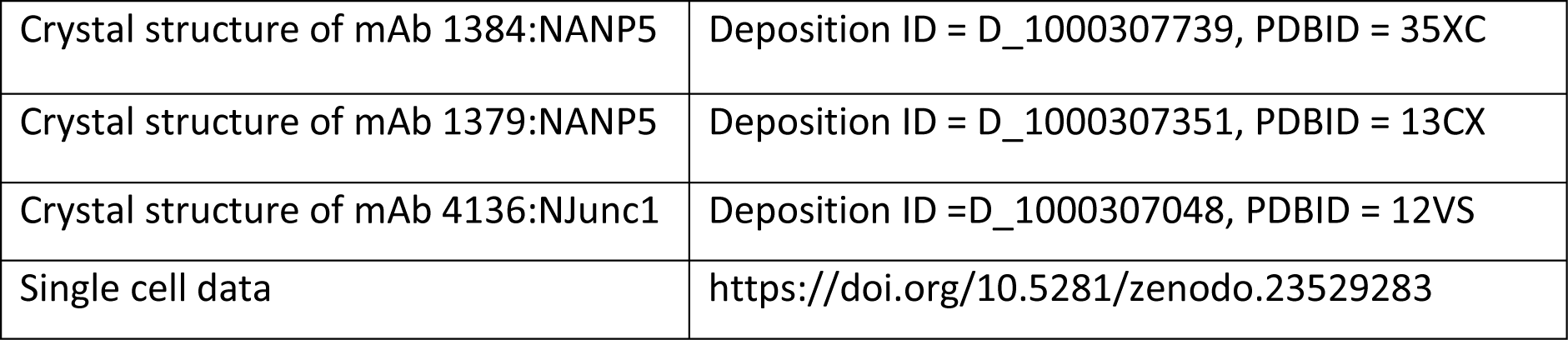

### EXPERIMENTAL MODEL AND STUDY PARTICIPANT DETAILS

#### Mice

For immunization experiments, female C57BL/6J mice (Janvier labs) were maintained at a specific pathogen free facility of the Central Animal Laboratory of the German Cancer Research Center. All C57BL/6J mouse procedures were approved by the regional authorities in Karlsruhe, Germany (animal project numbers G-255/17 and G-278/20) and experiments were conducted in accordance with the German Animal Protection Law.

#### Cell lines

Expi293 cells were used to produce recombinant monoclonal antibodies. Cells were maintained at 37 °C and 8% CO2 in Expi293 expression medium under constant shaking at 180 rpm. Triple knock-out (TKO)^59^ pre-B cells expressing NANP-reactive B cell antigen receptors 1210 and 1210_V50I used for B cell activation assays^38^ were cultured in IMDM supplemented with IL-7, Pen-Strep, glutamine, FCS and β-mercapthoethanol at 37 °C and 5% CO2 in 6-well plates.

#### Mosquitoes

*Anopheles coluzzii* Ngousso strain^60^ were kept at 28 °C, 70–80% humidity and 12:12 h light-dark cycle and were used for the production of *P. falciparum* NF54 sporozoites for *in vitro* traversal assays.

#### *P. falciparum* cultures and mosquito infections

*P. falciparum* NF54 parasites (a kind gift of Prof. R. Sauerwein) were cultured in O+ human red blood cells (Haema, Berlin) at 37 °C, 4% CO2 and 3% O2 in a Heracell 150i Tri-gas incubator (Thermo Fisher Scientific). For gametocyte production, asynchronous asexual parasite cultures were diluted to 1% parasitemia and 4% hematocrit and maintained with daily change of RPMI-1640 medium (Thermo Fisher Scientific) supplemented with 10% human A+ serum (Haema, Berlin) and 10 mM hypoxanthine (c-c-Pro). At day 14 after induction, mature gametocytes were enumerated in a hemocytometer (Neubauer). The next day, parasites were diluted to 0.07-0.14% gametocyteamia in fresh red blood cells with human A+ serum (Haema, Berlin) at 50% hematocrit and used for mosquito infections. *A. coluzzii* mosquitoes were infected via artificial midi-feeders (Glass Instruments, the Netherlands) for 15 min and kept at 26 °C and 80% humidity in a controlled S3 facility in accordance with local safety authorizations (Landesamt für Gesundheit und Soziales Berlin, Germany, LAGeSo, project number 297/13). Infected mosquitoes received an additional uninfected blood meal 8 days post infection.

### METHOD DETAILS

#### Immunogen expression and purification

The immunogens SR PfCSP FtNP and LR PfCSP FtNP were expressed in HEK293F cells as secreted in the supernatant and subsequently purified from filtered supernatant via StrepTrap HP followed by TEV cleavage of the Strep-II tag for 3 h at room temperature (RT), as previously described^29^. Cleaved immunogens were further purified via an additional StrepTrap HP to remove any remaining uncleaved material before size exclusion chromatography (Superose 6 Increase 10/300 GL) in PBS and sterile filtering prior to storage at -80 °C.

#### Field-flow fractionation coupled with multi-angle light scattering (FFF-MALS)

An experimental setup was created to ensure particles of the calculated masses of SR and LR PfCSP FtNPs bound to the theoretical maximum number of 1210-V50I Fab molecules (72 and 168 Fabs per PfCSP FtNP, respectively) were separable within the linear range. This was achieved using a 2-min focus step and a 40-min linear decline in crossflow. After overnight equilibration in PBS buffer, the experiment was calibrated by running 25 µL of thyroglobulin at 1.5 µM. Samples were prepared by mixing 0.24 µM solutions of the SR and LR PfCSP FtNPs with 72 µM solutions of 1210-V50I Fabs (1:300 molar ratio) and incubation for 1 h. The samples were then clarified at 10,000 rcf for 10 min before loading 50 µL into the Wyatt Eclipse FFF-MALS-DLS-RI system. Experimental data was analyzed using the ASTRA software, with the molar mass of the peaks calculated using the Debye model and 0 fit degree from the refractive index signal.

#### B cell activation assay

B cell activation experiments were performed as previously described^38^. Work with Indo-1 was performed in the dark. Indo-1 stock solution was prepared by dissolving 50 μg Indo-1 in 25 μL DMSO. The staining solution was prepared by mixing 25 μL Indo-1 stock solution with 25 μL Pluronic F-127 and 113 μL FCS and incubating for 5 min at room temperature (RT). TKO pre-B cells^38,59^ cultured in Iscove’s Modified Dulbecco Medium (IMDM) containing 1% fetal calf serum (FCS) were adjusted to 5 × 10^5^ cells/mL. Cells were loaded with Indo-1 for 45 min at 37 °C by adding 15 μL of staining solution to 2 mL cell suspension and gentle inversion of the tubes every 15 min. Following Indo-1 loading, 5 × 10⁵ cells (1 mL) were transferred into 1.5-mL tubes and washed by adding 0.5 mL IMDM with 1% FCS followed by centrifugation at 400 × *g* for 5 min at 4 °C. Supernatants were discarded, and cells were resuspended in 0.5 mL IMDM with 1% FCS and maintained on ice until acquisition. Flow cytometry was performed using a LSRFortessa. Prior to measurement, each sample was pre-warmed individually for 10 min at 37 °C. Background signal was recorded for 30 s. Cells were then stimulated by adding 5ng/mL of SR or LR immunogen in IMDM with 1% FCS and immediate vortexing before continuing the recording for another 5 min. Anti-IgM mAb, anti-Igk mAb or ionomycin were used as positive controls. IMDM with 1% FCS was used as a negative control. After each measurement, the flow cytometer was washed with water. Each experiment was completed within 2 h to minimize variability in cell signaling. Activation strength was measured as the median Indo-1 405/485 fluorescence intensity ratio.

#### Mouse immunization experiments

For immunization studies, aliquots of frozen PfCSP FtNPs were thawed on ice and mixed 1:1 v/v with Sigma Adjuvant System (SAS) according to the manufacturer’s instruction. Seven- to nine-week-old C57BL/6J mice were immunized subcutaneously (s.c.) with 10 µg SR or LR PfCSP FtNP in 200 µL by injecting 100 µL immunogen-adjuvant mixture at the right and at the left side of the tail base. Control animals received SAS in PBS. Booster immunizations were performed 28 days after the prime.

#### Serum and tissue sampling

Peripheral whole blood was collected from the submandibular vein into Microvette® 200 Serum Gel CAT vials. Serum was prepared according to the manufacturer’s instruction. Mice were sacrificed 7 days after the prime (I+7), 21 days after the prime (I+21) and 7 days after the boost (II+7) immunization by cervical dislocation. Inguinal, brachial, and axillary lymph nodes (LNs), spleens, and bone marrow were collected in PBS on ice. Cell suspensions from pooled LNs and from spleens were prepared by mechanical dissociation through a 40 μm cell strainer. Bone marrow cell suspensions were obtained by centrifugation of femurs cut at the epiphyses. Cells were washed with PBS. For cryopreservation, cells were pelleted by centrifugation and resuspended in fetal bovine serum (FCS) containing 10% DMSO. Corning CoolCell containers were used to freeze the cells.

#### *P. falciparum* sporozoite hepatocyte traversal assay

The human hepatocyte line HC-04^61^ was cultured at 37 °C and 5% CO2 in HC-04 medium (MEM and Ham’s F-12 Nutrient Mix (Gibco) 1:1 vol/vol mix, 15 mM HEPES, 1.5 g/L NaHCO3, 2.5 mM additional L-glutamine, 10% heat inactivated fetal bovine serum and 1X Penicillin-Streptomycin (Gibco). Infected mosquitoes were collected at 13-15 days post infection. Sporozoites were isolated in HC-04 medium by dissecting and grinding mosquito thorax portions containing the salivary glands with glass pestles, followed by filtering the extracts with a 40 µm cell strainer. The isolated salivary gland sporozoites were enumerated in a hemocytometer and used for traversal assays as previously described^29^. Briefly, sera from individual mice from the same experimental group were pooled in an equivolumetric fashion. Pooled sera were adjusted to 100 µg/mL NANP titers (determined by ELISA) with naïve BL6 mouse serum (Innovative Research) and further diluted 1:100 in the assay. Selected monoclonal antibodies (IgG1) isolated and expressed as described below were diluted to 1.25 µg/mL. Salivary gland Pf sporozoites in HC-04 medium were pre-incubated with diluted pooled serum samples or monoclonal antibodies for 30 min on ice and added to HC-04 cells for 2 h at 37 °C and 5% CO2 in the presence of 0.5 mg/mL Dextran-Tetramethylrhodamine (Invitrogen). Cells were washed, trypsinized and fixed with 1% PFA in PBS before measuring dextran positivity using FACS LSR II or a Symphony A5 instruments (BD Biosciences). Data analysis was performed as in ^29^ by subtraction of the background (% dextran-positive cells treated with uninfected mosquito salivary gland material) and normalization to the maximum Pf traversal capacity (% dextran-positive cells treated with salivary gland Pf sporozoites without serum) using FlowJo V.10.8 (Tree Star).

#### Serum IgG ELISA

Antigen ELISAs were performed as described^26^, with modifications. Briefly, 384-well high binding polystyrene plates were coated overnight at 4 °C with 2 µg/mL peptide GKQPADGNPDP(NANPNVDP)_3_(NANP)_5_ (referred to as PfCSP), (NANP)_5_ (referred to as repeat), GKQPADGNPDPNANPNVDPNANP (referred to as junction). Plates were washed three times with 0.05% Tween-20 in PBS using an Aquamax 2000 plate washer before blocking with 50 µL of containing 4% BSA for 1 h at RT. Plates were washed before adding 20 µL per serum prediluted in 1% BSA in PBS per well followed by incubation for 90 min at RT. Following two rounds of washing, plates were incubated for 1 h at RT with HRP-conjugated goat anti-mouse IgG diluted 1:1,000 in PBS containing 1% BSA. After washing, 20 µl/well of one-step ABTS substrate (Roche) was added. The enzymatic reaction was stopped by addition of 20 µL/well of 1× KPL ABTS Peroxidase Stop Solution. Absorbance at optical density (OD) 405 nm was measured using an Infinite M1000 plate reader. Antigen-specific IgG concentrations were quantified by comparison to a mouse IgG1 standard of known concentration on the same plate.

#### Serum IgG ELISA to determine the degree of junction and repeat cross-reactivity

The relative proportion of cross-reactive antibodies in serum samples was determined in duplicate measurements with serum samples pre-diluted in 1x PBS containing 1% BSA (1:2,000 to 1:20,000). Diluted serum samples were mixed 1:1 (v/v) with the PfCSP-junction-peptide diluted in 1x PBS containing 1 % BSA to achieve a final peptide concentration of 50 µg/mL and incubated for 1.5 h at room temperature (RT). Control serum samples from non-immunized mice were mixed 1:1 (v/v) with PBS containing 1% BSA. Samples were transferred to (NANP)₅ peptide-coated and blocked 384-well plates and incubated for 1.5 h at RT. All subsequent steps were performed as described above. The strength of PfCSP-junction blocking was used as estimate for the proportion of cross-reactive antibodies and was determined. The relative proportion of cross-reactive antibodies was calculated as 1-(OD405 junction block / OD405 PBS control).

#### Serum IgG avidity ELISA

PfCSP avidity ELISAs were performed following the serum IgG ELISA protocol described above with the following changes. Incubation of the serum samples with the antigen-coated, blocked and washed plates was performed in duplicates measurements. After incubation, 20 µl/well of 1 M Sodium thiocyanate (NaSCN) or 1x PBS were added to one of the duplicates. Following 15 minutes incubation at RT, the plates were washed 6 x with 0.05 % Tween 20 in PBS. The relative avidity was calculated as the ratio of the calculated IgG concentration of the NaSCN-treated sample and its corresponding PBS-treated control (anti-PfCSP IgG [µg/mL] NaSCN treated/anti-PfCSP IgG [µg/mL] PBS treated).

#### Preparation of PfCSP tetramers for flow cytometric analysis

The PfCSP tetramers used in flow cytometry were prepared as previously described ^29^. In brief, biotinylated PfCSP (GKQPADGNPDPNANPNVDPNANPNVDPNANPNVDP-bio) at 0.64 μg/µl in PBS was slowly mixed with either streptavidin (SA)-PE or SA-APC at a 1:4.1 molar ratio. After overnight incubation at 4 °C in the dark, unbound peptide was removed by filtration followed by three washing steps using 50K membrane filtration tubes according to the manufacturer’s instructions. Tetramers were subsequently recovered from the filter column. Both tetramers were mixed and adjusted to a final concentration of 87.5 pmol/mL with PBS containing 2% FCS.

#### Flow cytometric analysis

Flow cytometric analyses were performed as previously described^29^. Briefly, single-cell suspensions from lymphoid organs of immunized C57BL/6J mice were incubated with 50ul of anti-CD16/CD32 Fc-receptor blocking antibody (2.4G2) in FACS buffer for 15 min at 4 °C. After washing with PBS, samples were incubated for 1 h at RT in 80 µl of freshly prepared tetramer solution at a concentration of 87.5 pmol/mL in FACS buffer. Cells were then washed again and incubated with the respective antibody cocktails in PBS containing 2% FCS for 30 min at 4 °C. LN and spleen samples were stained with anti-GL-7 FITC (GL-7), anti-CD38-PE/Cy7 (90), anti-IgD-APC/Cy7 (11-26c.2a), anti-CD19-AF700 (6D5), anti-IgM-BV786 (II/41), anti-IgG1-BV510 (RMG1-1), anti-IgG2a/b-BV510 (R2-40), anti-IgG3-BV510 (R40-82), anti-TACI-BV421 (8F10), anti-CD138-BV605 (281-2). For BM samples, the staining panel comprised anti-IgA-FITC, anti-TACI-BV421 (8F10), anti-IgD-APC/Cy7 (11-26c.2a), anti-IgM-BV786 (II/41), anti-B220-BV711 (RA3-6B2), anti-CD138-BV605 (281-2), anti-CD19-AF700 (6D5), anti-IgG1-BV510 (RMG1-1), anti-IgG2a/b-BV510 (R2-40), anti-IgG3-BV510 (R40-82). Cells were washed and incubated with the live-dead marker 7-aminoactinomycin D (7-AAD) for 10 min at 4 °C in the dark. Data was collected on a BD Aria II flow cytometer, using the BD FACS Diva software. Cell events were analyzed using the FlowJo v10.7.2 software.

#### Single cell analysis

Single-cell sorting was performed as previously described^62,63^. Briefly, single-cell suspensions from lymphoid organs of immunized mice were stained as described above for flow cytometric analysis. Single PfCSP-tetramer reactive or non-reactive GC B cells or PCs were isolated using the index-sort option of the BD FACS Diva software. GC B cells were defined as live, single leukocytes with CD19+CD138-CD38-GL7+ phenotype, and PCs as live, single leukocytes with CD138+TACI+ phenotype. PfCSP-reactive cells were defined as PfCSP-tetramer-APC and PfCSP-tetramer-PE double positive. PfCSP non-reactive cells lacked reactivity with both tetramers. Target cells were deposited into individual wells of a 384-well plate containing 2 μl of sort mix containing nuclease free water, PBS, RNAsin, NP-40, DTT and random hexamer primers using a BD Aria II flow cytometer, and BD FACS Diva software. Plates were immediately sealed, frozen on dry ice, and stored at -80 °C until further processing.

#### Ig gene amplification, sequencing, and analysis

*Igh, Igk*, and *Igl* genes were amplified and sequenced as previously described^62–64^. Briefly, complementary DNA (cDNA) was synthesized using random hexamer primers. Ig transcripts were amplified using a nested matrix polymerase chain reaction (PCR) approach with barcoded primers included in the second PCR as described^62,64^. Gene sequencing libraries were prepared from pooled and purified amplicons by adaptor ligation using IDT for Illumina – TruSeq DNA UD Indexes v2 and TruSeq Nano DNA Low Throughput Library Prep Kit. After 300–base pair paired-end sequencing (Functional genomic center Zürich (FGCZ-ETH)), high-quality reads from the same plate and well were combined into consensus sequences. Germline assignment and sequence annotation of the consensus sequences was performed as previously described^65^. Sequence analysis was performed using R version 4.3.2 (R Core Team (2021) R: A Language and Environment for Statistical Computing. R Foundation for Statistical Computing, Vienna. https://www.R-project.org).

#### Recombinant monoclonal antibody production

Ig genes from cells with paired *Ighv* and *Igkv* or *Iglv* gene sequence information were cloned into human Igγ1 (AbVec2.0-IGHG1, Genbank ID: LT615368) and Igκ (AbVec1.1-IGKC, Genbank ID: LT615369) or Igλ expression vectors, respectively, as previously described^62,63^. Recombinant monoclonal antibodies were expressed in Expi293 cells following manufacturer´s recommendations.

#### BCR selection for mAb expression cloning

Cells from draining LNs, spleen or BM across the different timepoints (I+7, I+21 and II+7) were evaluated for expression cloning using a numeric scoring system. This system incorporated different criteria including staining with bait (Tet+ cells), exhibition of an enriched V-heavy/V-light chain combination, relative clone size at the donor level and its overlap into different populations or tissues, the total SHM count in the V-heavy and V-light chains and class switching (isotype). The overall score was determined by summing the individual scores for each criterion. High-scoring cells were selected for expression cloning from each animal (n=5 mice per group and per timepoint).

#### Monoclonal antibody ELISA

mAb ELISAs were performed as described previously^66^, with modifications. In brief, high-binding 384-well polystyrene plates were incubated with 25 μL of the indicated peptides at 50 ng in PBS per well overnight at 4 °C. Plates were washed three times with PBS containing 0.005% Tween-20, incubated with 50 μL of 1% BSA in PBS for 1 h at RT, and washed again. mAbs were applied at a starting concentration of 5 µg/mL and at seven serial 1:2 dilutions. Plates were incubated for 1.5 h at RT, washed, and incubated for 1 h at RT with HRP-conjugated goat anti-human IgG diluted 1:1,000 in PBS containing 1% BSA.

High sensitivity ELISAs were performed with antibody complexes obtained by incubation of the monoclonal antibodies at 4 µg/mL with the goat anti-human IgG-HRP secondary antibody at 1:1,000 for 1 h at RT prior to transfer to the antigen-coated plates and incubation as described above. Following incubation with the secondary antibody, plates were washed six times with PBS containing 0.005% Tween-20 and developed with 20 µL/well of One-Step ABTS substrate. PBS alone, and the non-PfCSP-reactive antibody mGO53^67^ were included as negative controls. The threshold for antigen-reactivity was defined as the mean OD405 of the negative control antibodies plus two times the SDs. Area under the curve values (AUC) were calculated using GraphPad Prism version 10.2.0.

#### Crystallization and structure determination

Purified Fabs of 4136, 1379, and 1384 were concentrated and mixed with various peptides to a final concentration between 8 and 15 mg/mL at a 1:3 molar ratio. At a Fab concentration of 13 mg/mL, 4136:N-Junc-1 co-crystals grew in 0.2 M potassium sodium tartrate, 0.1 M sodium citrate pH 5.6, 2 M ammonium sulfate, and were cryoprotected in 15% ethylene glycol (w/v). At a Fab concentration of 10 mg/mL, 1379:NANP5 co-crystals grew in 0.1 M Bis-Tris: HCl pH 5.5, 2 M ammonium sulfate, and were cryoprotected in 15% ethylene glycol (w/v). At a Fab concentration of 12 mg/mL, 1384:NANP5 co-crystals grew in 0.2 M magnesium formate pH 5.9, 20 % (w/v) PEG 3350, and were cryoprotected in 15% ethylene glycol (w/v). All crystals were harvested after ∼50 days of crystal growth.

Datasets were collected at the CMCF-ID beamline at the Canadian Light Source (CLS) and were processed and scaled using XDS or DIALS^68,69^. The structures were determined by molecular replacement using Phaser^70^. Iterative refinement was carried out using phenix.refine and Coot^71,72^; the software were accessed through SBGrid^73^. Interchain HBs, BSA measurements, and theoretical ΔG measurements were determined by the PDBePISA server^74^. Figure-making for the resulting models, including additional analyses for the presence of steric clashes in in-silico models of 1379:N-Junc-1 and 1384:N-Junc-1, were done using PyMol (The PyMOL Molecular Graphics System, Version 2.5.5, Schrödinger, LLC).

#### Surface plasmon resonance (SPR)

SPR measurements were performed using a Biacore T200 instrument docked with an S-series CM5 sensor chip, as described^48^. Briefly, human antibody capture kit was used for immobilization of anti-human IgG antibody by amine coupling following the manufacturer’s instructions. Hepes (10 mM) with 150 mM NaCl at pH 7.4 was used as running buffer. Equal concentrations of the sample antibody and isotype control (mGo53^67^ were captured in the sample and reference flow cells, respectively. Running buffer was injected at a rate of 10 μL/min for 20 min to stabilize the flow cells. The respective peptides (NANP5, PfCSP) were injected at 0.015, 0.09, 0.55, 3.3 and 20 μM in running buffer at a rate of 30 μl/min. The flow cells were regenerated with 3 M MgCl2. The data were fit using 1:1 binding model or steady-state kinetic analysis using the Biacore T200 software version 2.0.

### QUANTIFICATION AND STATISTICAL ANALYSIS

Statistical analysis was performed using GraphPad Prism (version 10.6.1) or R version 4.3.2 (R Core Team (2021) R: A Language and Environment for Statistical Computing. R Foundation for Statistical Computing, Vienna. https://www.R-project.org). Tests are described in the Figure legends. *P* values below 0.05 were considered significant and indicated by asterisks (*P < 0.05; **P < 0.01; ***P < 0.001, ****P < 0.0001).

## Supplemental tables

**Table S1. Overview of cell numbers**

**Table S2. Information on cloned mAbs**

**Table S3. Data collection and refinement statistics for mAbs 4136, 1379, and 1384**

## References

1. Plotkin, S.A. (2020). Updates on immunologic correlates of vaccine-induced protection. Vaccine 38, 2250–2257. 10.1016/j.vaccine.2019.10.046.

2. Ben-Akiva, E., Chapman, A., Mao, T., and Irvine, D.J. (2025). Linking vaccine adjuvant mechanisms of action to function. Sci. Immunol. 10, eado5937. 10.1126/sciimmunol.ado5937.

3. Kato, Y., Abbott, R.K., Freeman, B.L., Haupt, S., Groschel, B., Silva, M., Menis, S., Irvine, D.J., Schief, W.R., and Crotty, S. (2020). Multifaceted Effects of Antigen Valency on B Cell Response Composition and Differentiation In Vivo. Immunity 53, 548–563.e8. 10.1016/j.immuni.2020.08.001.

4. Nguyen, B., and Tolia, N.H. (2021). Protein-based antigen presentation platforms for nanoparticle vaccines. NPJ Vaccines 6, 70. 10.1038/s41541-021-00330-7.

5. Bachmann, M.F., Rohrer, U.H., Kündig, T.M., Bürki, K., Hengartner, H., and Zinkernagel, R.M. (1993). The influence of antigen organization on B cell responsiveness. Science 262, 1448–1451. 10.1126/science.8248784.

6. Graham, B.S., Gilman, M.S.A., and McLellan, J.S. (2019). Structure-Based Vaccine Antigen Design. Annu Rev Med 70, 91–104. 10.1146/annurev-med-121217-094234.

7. Ols, S., Lenart, K., Arcoverde Cerveira, R., Miranda, M.C., Brunette, N., Kochmann, J., Corcoran, M., Skotheim, R., Philomin, A., Cagigi, A., et al. (2023). Multivalent antigen display on nanoparticle immunogens increases B cell clonotype diversity and neutralization breadth to pneumoviruses. Immunity 56, 2425–2441.e14. 10.1016/j.immuni.2023.08.011.

8. Marcandalli, J., Fiala, B., Ols, S., Perotti, M., De Van Der Schueren, W., Snijder, J., Hodge, E., Benhaim, M., Ravichandran, R., Carter, L., et al. (2019). Induction of Potent Neutralizing Antibody Responses by a Designed Protein Nanoparticle Vaccine for Respiratory Syncytial Virus. Cell 176, 1420–1431.e17. 10.1016/j.cell.2019.01.046.

9. Corbett, K.S., Moin, S.M., Yassine, H.M., Cagigi, A., Kanekiyo, M., Boyoglu-Barnum, S., Myers, S.I., Tsybovsky, Y., Wheatley, A.K., Schramm, C.A., et al. (2019). Design of Nanoparticulate Group 2 Influenza Virus Hemagglutinin Stem Antigens That Activate Unmutated Ancestor B Cell Receptors of Broadly Neutralizing Antibody Lineages. mBio 10, e02810–18. 10.1128/mBio.02810-18.

10. Kaur, S., Kumar, V., Singh, K., Behl, A., Arpna, Mishra, P.C., and Hora, R. (2026). Structural and functional insights from detailed computational analysis of Plasmodium repetome. J Genet 105, 4. 10.1007/s12041-025-01516-x.

11. Singer, M., Kanatani, S., Castillo, S.G., Frischknecht, F., and Sinnis, P. (2024). The Plasmodium circumsporozoite protein. Trends in Parasitology 40, 1124–1134. 10.1016/j.pt.2024.10.017.

12. Dintzis, H.M., Dintzis, R.Z., and Vogelstein, B. (1976). Molecular determinants of immunogenicity: the immunon model of immune response. Proc Natl Acad Sci U S A 73, 3671–3675. 10.1073/pnas.73.10.3671.

13. Klaus, G.G.B., and Humphrey, J.H. (1974). The immunological properties of haptens coupled to thymus-independent carrier molecules. I. The characteristics of the immune response to dinitrophenyl-lysine-substituted pneumococcal polysaccharide (SIII) and levan. European Journal of Immunology 4, 370–377. 10.1002/eji.1830040513.

14. Vos, Q., Lees, A., Wu, Z.Q., Snapper, C.M., and Mond, J.J. (2000). B-cell activation by T-cell-independent type 2 antigens as an integral part of the humoral immune response to pathogenic microorganisms. Immunol. Rev. 176, 154–170. 10.1034/j.1600-065X.2000.00607.x

15. Stein, K.E. (1992). Thymus-Independent and Thymus-Dependent Responses to Polysaccharide Antigens. Journal of Infectious Diseases 165, S49–S52. 10.1093/infdis/165-Supplement_1-S49.

16. Victora, G.D., and Nussenzweig, M.C. (2022). Germinal Centers. Annu. Rev. Immunol. 40, 413–442. 10.1146/annurev-immunol-120419-022408.

17. Casares, S., Brumeanu, T.-D., and Richie, T.L. (2010). The RTS,S malaria vaccine. Vaccine 28, 4880–4894. 10.1016/j.vaccine.2010.05.033.

18. Collins, K.A., Snaith, R., Cottingham, M.G., Gilbert, S.C., and Hill, A.V.S. (2017). Enhancing protective immunity to malaria with a highly immunogenic virus-like particle vaccine. Sci Rep 7, 46621. 10.1038/srep46621.

19. RTS,S Clinical Trials Partnership (2015). Efficacy and safety of RTS,S/AS01 malaria vaccine with or without a booster dose in infants and children in Africa: final results of a phase 3, individually randomised, controlled trial. Lancet 386, 31–45. 10.1016/S0140-6736(15)60721-8

20. Datoo, M.S., Dicko, A., Tinto, H., Ouédraogo, J.-B., Hamaluba, M., Olotu, A., Beaumont, E., Ramos Lopez, F., Natama, H.M., Weston, S., et al. (2024). Safety and efficacy of malaria vaccine candidate R21/Matrix-M in African children: a multicentre, double-blind, randomised, phase 3 trial. The Lancet 403, 533–544. 10.1016/S0140-6736(23)02511-4.

21. Tan, J., Sack, B.K., Oyen, D., Zenklusen, I., Piccoli, L., Barbieri, S., Foglierini, M., Fregni, C.S., Marcandalli, J., Jongo, S., et al. (2018). A public antibody lineage that potently inhibits malaria infection through dual binding to the circumsporozoite protein. Nat Med 24, 401–407. 10.1038/nm.4513.

22. Kisalu, N.K., Idris, A.H., Weidle, C., Flores-Garcia, Y., Flynn, B.J., Sack, B.K., Murphy, S., Schön, A., Freire, E., Francica, J.R., et al. (2018). A human monoclonal antibody prevents malaria infection by targeting a new site of vulnerability on the parasite. Nat Med 24, 408–416. 10.1038/nm.4512.

23. Julien, J.-P., and Wardemann, H. (2019). Antibodies against Plasmodium falciparum malaria at the molecular level. Nat Rev Immunol 19, 761–775. 10.1038/s41577-019-0209-5.

24. Wang, L.T., Pereira, L.S., Flores-Garcia, Y., O’Connor, J., Flynn, B.J., Schön, A., Hurlburt, N.K., Dillon, M., Yang, A.S.P., Fabra-García, A., et al. (2020). A Potent Anti-Malarial Human Monoclonal Antibody Targets Circumsporozoite Protein Minor Repeats and Neutralizes Sporozoites in the Liver. Immunity 53, 733–744.e8. 10.1016/j.immuni.2020.08.014.

25. Williams, K.L., Guerrero, S., Flores-Garcia, Y., Kim, D., Williamson, K.S., Siska, C., Smidt, P., Jepson, S.Z., Li, K., Dennison, S.M., et al. (2024). A candidate antibody drug for prevention of malaria. Nat Med 30, 117–129. 10.1038/s41591-023-02659-z.

26. Murugan, R., Scally, S.W., Costa, G., Mustafa, G., Thai, E., Decker, T., Bosch, A., Prieto, K., Levashina, E.A., Julien, J.-P., et al. (2020). Evolution of protective human antibodies against Plasmodium falciparum circumsporozoite protein repeat motifs. Nat Med 26, 1135–1145. 10.1038/s41591-020-0881-9.

27. Langowski, M.D., Khan, F.A., Bitzer, A.A., Genito, C.J., Schrader, A.J., Martin, M.L., Soto, K., Zou, X., Hadiwidjojo, S., Beck, Z., et al. (2020). Optimization of a *Plasmodium falciparum* circumsporozoite protein repeat vaccine using the tobacco mosaic virus platform. Proc. Natl. Acad. Sci. U.S.A. 117, 3114–3122. 10.1073/pnas.1911792117.

28. Langowski, M.D., Khan, F.A., Savransky, S., Brown, D.R., Balasubramaniyam, A., Harrison, W.B., Zou, X., Beck, Z., Matyas, G.R., Regules, J.A., et al. (2022). Restricted valency (NPNA)n repeats and junctional epitope-based circumsporozoite protein vaccines against Plasmodium falciparum. NPJ Vaccines 7, 13. 10.1038/s41541-022-00430-y.

29. Ludwig, J., Scally, S.W., Costa, G., Hoffmann, S., Murugan, R., Lossin, J., Prieto, K., Obraztsova, A., Lobeto, N., Franke-Fayard, B., et al. (2023). Glycosylated nanoparticle-based PfCSP vaccine confers long-lasting antibody responses and sterile protection in mouse malaria model. npj Vaccines 8, 52. 10.1038/s41541-023-00653-7.

30. Krenger, P.S., Roques, M., Vogt, A.-C.S., Pardini, A., Rothen, D.A., Balke, I., Schnider, S.T., Mohsen, M.O., Heussler, V.T., Zeltins, A., et al. (2024). Probing novel epitopes on the Plasmodium falciparum circumsporozoite protein for vaccine development. NPJ Vaccines 9, 225. 10.1038/s41541-024-01006-8.

31. Langowski, M.D., Francica, J.R., Roederer, A.L., Hurlburt, N.K., Rodarte, J.V., Da Silva Pereira, L., Flynn, B.J., Bonilla, B., Dillon, M., Kiyuka, P., et al. (2025). Elicitation of liver-stage immunity by nanoparticle immunogens displaying P. falciparum CSP-derived antigens. npj Vaccines 10, 87. 10.1038/s41541-025-01140-x.

32. Tripathi, P., Koo, J.-H., Chen, X., Silva Pereira, L.D., Dillon, M., Zhang, B., Lofgren, M., Nguyen, K.T., Teng, I.-T., Bonilla, B., et al. (2026). Protective immunity against malaria by a nanoparticle CIS43-based junctional vaccine alone or in combination with R21. npj Vaccines 11, 133. 10.1038/s41541-026-01455-3.

33. Koo, J.-H., Tripathi, P., Flores-Garcia, Y., Miura, K., Bayarsaikhan, G., Shen, C.-H., Weldon, S.R., Kratochvil, S., Prum, T., Albowaidey, A.A., et al. (2026). Overcoming immunogenic gaps in malaria subunit vaccines by broadening CSP regions targeted. Journal of Experimental Medicine 223, e20260846. 10.1084/jem.20260846.

34. Jelínková, L., Jhun, H., Eaton, A., Petrovsky, N., Zavala, F., and Chackerian, B. (2021). An epitope-based malaria vaccine targeting the junctional region of circumsporozoite protein. npj Vaccines 6, 13. 10.1038/s41541-020-00274-4.

35. Kratochvil, S., Shen, C.-H., Lin, Y.-C., Xu, K., Nair, U., Da Silva Pereira, L., Tripathi, P., Arnold, J., Chuang, G.-Y., Melzi, E., et al. (2021). Vaccination in a humanized mouse model elicits highly protective PfCSP-targeting anti-malarial antibodies. Immunity 54, 2859–2876.e7. 10.1016/j.immuni.2021.10.017.

36. Thai, E., Murugan, R., Binter, Š., Burn Aschner, C., Prieto, K., Kassardjian, A., Obraztsova, A.S., Kang, R.W., Flores-Garcia, Y., Mathis-Torres, S., et al. (2023). Molecular determinants of cross-reactivity and potency by VH3-33 antibodies against the Plasmodium falciparum circumsporozoite protein. Cell Reports 42, 113330. 10.1016/j.celrep.2023.113330.

37. Alexander, J., Fikes, J., Hoffman, S., Franke, E., Sacci, J., Appella, E., Chisari, F.V., Guidotti, L.G., Chesnut, R.W., Livingston, B., et al. (1998). The optimization of helper T lymphocyte (HTL) function in vaccine development. Immunol Res 18, 79–92. 10.1007/BF02788751.

38. Imkeller, K., Scally, S.W., Bosch, A., Martí, G.P., Costa, G., Triller, G., Murugan, R., Renna, V., Jumaa, H., Kremsner, P.G., et al. (2018). Antihomotypic affinity maturation improves human B cell responses against a repetitive epitope. Science 360, 1358–1362. 10.1126/science.aar5304.

39. Chatterjee, D., Lewis, F.J., Sutton, H.J., Kaczmarski, J.A., Gao, X., Cai, Y., McNamara, H.A., Jackson, C.J., and Cockburn, I.A. (2021). Avid binding by B cells to the Plasmodium circumsporozoite protein repeat suppresses responses to protective subdominant epitopes. Cell Reports 35, 108996. 10.1016/j.celrep.2021.108996.

40. Fisher, C.R., Sutton, H.J., Kaczmarski, J.A., McNamara, H.A., Clifton, B., Mitchell, J., Cai, Y., Dups, J.N., D’Arcy, N.J., Singh, M., et al. (2017). T-dependent B cell responses to Plasmodium induce antibodies that form a high-avidity multivalent complex with the circumsporozoite protein. PLOS Pathogens 13, e1006469. 10.1371/journal.ppat.1006469.

41. MacLean, A.J., Deimel, L.P., Zhou, P., ElTanbouly, M.A., Merkenschlager, J., Ramos, V., Santos, G.S., Hägglöf, T., Mayer, C.T., Hernandez, B., et al. (2025). Affinity maturation of antibody responses is mediated by differential plasma cell proliferation. Science 387, 413–420. 10.1126/science.adr6896.

42. Kucharska, I., Thai, E., Srivastava, A., Rubinstein, J.L., Pomès, R., and Julien, J.-P. (2020). Structural ordering of the Plasmodium berghei circumsporozoite protein repeats by inhibitory antibody 3D11. eLife 9, e59018. 10.7554/eLife.59018.

43. McDougal, C.E., Mkindi, C.G., Rodda, L.B., Lucarelli, C.V., Langowski, M.D., King, N.P., Jongo, S., Daubenberger, C., and Pepper, M. (2025). Dysfunctional memory B cell responses to the protective repeat region of the Plasmodium circumsporozoite protein are associated with waning humoral immunity. bioRxiv, 2025.12.19.695559. 10.64898/2025.12.19.695559.

44. Schaefer-Babajew, D., Binet, L., Silva Santos, G.S., Ruprecht, C., Deimel, L.P., ElTanbouly, M.A., Gharrassi, D., Lima Dos Reis, G., Uhe, C., Yao, K.-H., et al. (2026). Antibody-mediated diversification of primary and secondary humoral immune responses. Journal of Experimental Medicine 223, e20252590. 10.1084/jem.20252590.

45. Heyman, B. (2000). Regulation of antibody responses via antibodies, complement, and Fc receptors. Annu Rev Immunol 18, 709–737. 10.1146/annurev.immunol.18.1.709.

46. Cyster, J.G., and Wilson, P.C. (2024). Antibody modulation of B cell responses—Incorporating positive and negative feedback. Immunity 57, 1466–1481. 10.1016/j.immuni.2024.06.009.

47. McNamara, H.A., Idris, A.H., Sutton, H.J., Vistein, R., Flynn, B.J., Cai, Y., Wiehe, K., Lyke, K.E., Chatterjee, D., Kc, N., et al. (2020). Antibody Feedback Limits the Expansion of B Cell Responses to Malaria Vaccination but Drives Diversification of the Humoral Response. Cell Host & Microbe 28, 572–585.e7. 10.1016/j.chom.2020.07.001.

48. Murugan, R., Buchauer, L., Triller, G., Kreschel, C., Costa, G., Pidelaserra Martí, G., Imkeller, K., Busse, C.E., Chakravarty, S., Sim, B.K.L., et al. (2018). Clonal selection drives protective memory B cell responses in controlled human malaria infection. Sci. Immunol. 3, eaap8029. 10.1126/sciimmunol.aap8029.

49. Batista, F.D., and Neuberger, M.S. (2000). B cells extract and present immobilized antigen: implications for affinity discrimination. EMBO J 19, 513–520. 10.1093/emboj/19.4.513.

50. Foote, J., and Eisen, H.N. (1995). Kinetic and affinity limits on antibodies produced during immune responses. Proc. Natl. Acad. Sci. U.S.A. 92, 1254–1256. 10.1073/pnas.92.5.1254.

51. Batista, F.D., and Neuberger, M.S. (1998). Affinity Dependence of the B Cell Response to Antigen: A Threshold, a Ceiling, and the Importance of Off-Rate. Immunity 8, 751–759. 10.1016/S1074-7613(00)80580-4.

52. Schiepers, A., Van ’T Wout, M.F.L., Greaney, A.J., Zang, T., Muramatsu, H., Lin, P.J.C., Tam, Y.K., Mesin, L., Starr, T.N., Bieniasz, P.D., et al. (2023). Molecular fate-mapping of serum antibody responses to repeat immunization. Nature 615, 482–489. 10.1038/s41586-023-05715-3.

53. Martin, G.M., Torres, J.L., Pholcharee, T., Oyen, D., Flores-Garcia, Y., Gibson, G., Moskovitz, R., Beutler, N., Jung, D.D., Copps, J., et al. (2023). Affinity-matured homotypic interactions induce spectrum of PfCSP structures that influence protection from malaria infection. Nat Commun 14, 4546. 10.1038/s41467-023-40151-x.

54. Naghizadeh, M., Flores-Garcia, Y., Moskovitz, R., Erdogan, S.M., Martin, G.M., Ofori, E.A., Plieskatt, J., Cannac, F., MacGill, R.S., Nielsen, M.A., et al. (2026). Epitope-selective vaccine designs to elicit protective antibodies against the Plasmodium falciparum circumsporozoite protein. npj Vaccines 11, 197. 10.1038/s41541-026-01518-5.

55. Abbott, R.K., Lee, J.H., Menis, S., Skog, P., Rossi, M., Ota, T., Kulp, D.W., Bhullar, D., Kalyuzhniy, O., Havenar-Daughton, C., et al. (2018). Precursor Frequency and Affinity Determine B Cell Competitive Fitness in Germinal Centers, Tested with Germline-Targeting HIV Vaccine Immunogens. Immunity 48, 133–146.e6. 10.1016/j.immuni.2017.11.023.

56. Tas, J.M.J., Mesin, L., Pasqual, G., Targ, S., Jacobsen, J.T., Mano, Y.M., Chen, C.S., Weill, J.-C., Reynaud, C.-A., Browne, E.P., et al. (2016). Visualizing antibody affinity maturation in germinal centers. Science 351, 1048–1054. 10.1126/science.aad3439.

57. Gitlin, A.D., Shulman, Z., and Nussenzweig, M.C. (2014). Clonal selection in the germinal centre by regulated proliferation and hypermutation. Nature 509, 637–640. 10.1038/nature13300.

58. Turner, J.S., Benet, Z.L., and Grigorova, I.L. (2017). Antigen Acquisition Enables Newly Arriving B Cells To Enter Ongoing Immunization-Induced Germinal Centers. J Immunol 199, 1301–1307. 10.4049/jimmunol.1700267.

59. Meixlsperger, S., Köhler, F., Wossning, T., Reppel, M., Müschen, M., and Jumaa, H. (2007). Conventional Light Chains Inhibit the Autonomous Signaling Capacity of the B Cell Receptor. Immunity 26, 323–333. 10.1016/j.immuni.2007.01.012.

60. Harris, C., Lambrechts, L., Rousset, F., Abate, L., Nsango, S.E., Fontenille, D., Morlais, I., and Cohuet, A. (2010). Polymorphisms in Anopheles gambiae immune genes associated with natural resistance to Plasmodium falciparum. PLoS Pathog 6, e1001112. 10.1371/journal.ppat.1001112.

61. Sattabongkot, J., Yimamnuaychoke, N., Leelaudomlipi, S., Rasameesoraj, M., Jenwithisuk, R., Coleman, R.E., Udomsangpetch, R., Cui, L., and Brewer, T.G. (2006). Establishment of a human hepatocyte line that supports in vitro development of the exo-erythrocytic stages of the malaria parasites Plasmodium falciparum and P. vivax. Am J Trop Med Hyg 74, 708–715.

62. Rollenske, T., Murugan, R., Wardemann, H., and Busse, C.E. (2025). Expression Cloning of Antibodies from Single Human B Cells. In Lymphoma: Methods and Protocols, R. Küppers, ed. (Springer US), pp. 103–124. 10.1007/978-1-0716-4188-0_5.

63. Tiller, T., Meffre, E., Yurasov, S., Tsuiji, M., Nussenzweig, M.C., and Wardemann, H. (2008). Efficient generation of monoclonal antibodies from single human B cells by single cell RT-PCR and expression vector cloning. J Immunol Methods 329, 112–124. 10.1016/j.jim.2007.09.017.

64. Busse, C.E., Czogiel, I., Braun, P., Arndt, P.F., and Wardemann, H. (2014). Single-cell based high-throughput sequencing of full-length immunoglobulin heavy and light chain genes. Eur J Immunol 44, 597–603. 10.1002/eji.201343917.

65. Imkeller, K., Arndt, P.F., Wardemann, H., and Busse, C.E. (2016). sciReptor: analysis of single-cell level immunoglobulin repertoires. BMC Bioinformatics 17, 67. 10.1186/s12859-016-0920-1.

66. Triller, G., Scally, S.W., Costa, G., Pissarev, M., Kreschel, C., Bosch, A., Marois, E., Sack, B.K., Murugan, R., Salman, A.M., et al. (2017). Natural Parasite Exposure Induces Protective Human Anti-Malarial Antibodies. Immunity 47, 1197–1209.e10. 10.1016/j.immuni.2017.11.007.

67. Wardemann, H., Yurasov, S., Schaefer, A., Young, J.W., Meffre, E., and Nussenzweig, M.C. (2003). Predominant autoantibody production by early human B cell precursors. Science 301, 1374–1377. 10.1126/science.1086907.

68. Kabsch, W. (2010). Integration, scaling, space-group assignment and post-refinement. Acta Crystallogr D Biol Crystallogr 66, 133–144. 10.1107/S0907444909047374.

69. Winter, G., Waterman, D.G., Parkhurst, J.M., Brewster, A.S., Gildea, R.J., Gerstel, M., Fuentes-Montero, L., Vollmar, M., Michels-Clark, T., Young, I.D., et al. (2018). DIALS: implementation and evaluation of a new integration package. Acta Crystallogr D Struct Biol 74, 85–97. 10.1107/S2059798317017235.

70. McCoy, A.J., Grosse-Kunstleve, R.W., Adams, P.D., Winn, M.D., Storoni, L.C., and Read, R.J. (2007). Phaser crystallographic software. J Appl Crystallogr 40, 658–674. 10.1107/S0021889807021206.

71. Adams, P.D., Afonine, P.V., Bunkóczi, G., Chen, V.B., Davis, I.W., Echols, N., Headd, J.J., Hung, L.-W., Kapral, G.J., Grosse-Kunstleve, R.W., et al. (2010). PHENIX: a comprehensive Python-based system for macromolecular structure solution. Acta Crystallogr D Biol Crystallogr 66, 213–221. 10.1107/S0907444909052925.

72. Emsley, P., Lohkamp, B., Scott, W.G., and Cowtan, K. (2010). Features and development of Coot. Acta Crystallogr D Biol Crystallogr 66, 486–501. 10.1107/S0907444910007493.

73. Morin, A., Eisenbraun, B., Key, J., Sanschagrin, P.C., Timony, M.A., Ottaviano, M., and Sliz, P. (2013). Collaboration gets the most out of software. Elife 2, e01456. 10.7554/eLife.01456.

74. Krissinel, E., and Henrick, K. (2007). Inference of macromolecular assemblies from crystalline state. J Mol Biol 372, 774–797. 10.1016/j.jmb.2007.05.022.

