## Supplemental Material for "Intramolecular Epitope Valency Controls B Cell Affinity Maturation upon Malaria Nanoparticle Vaccination"

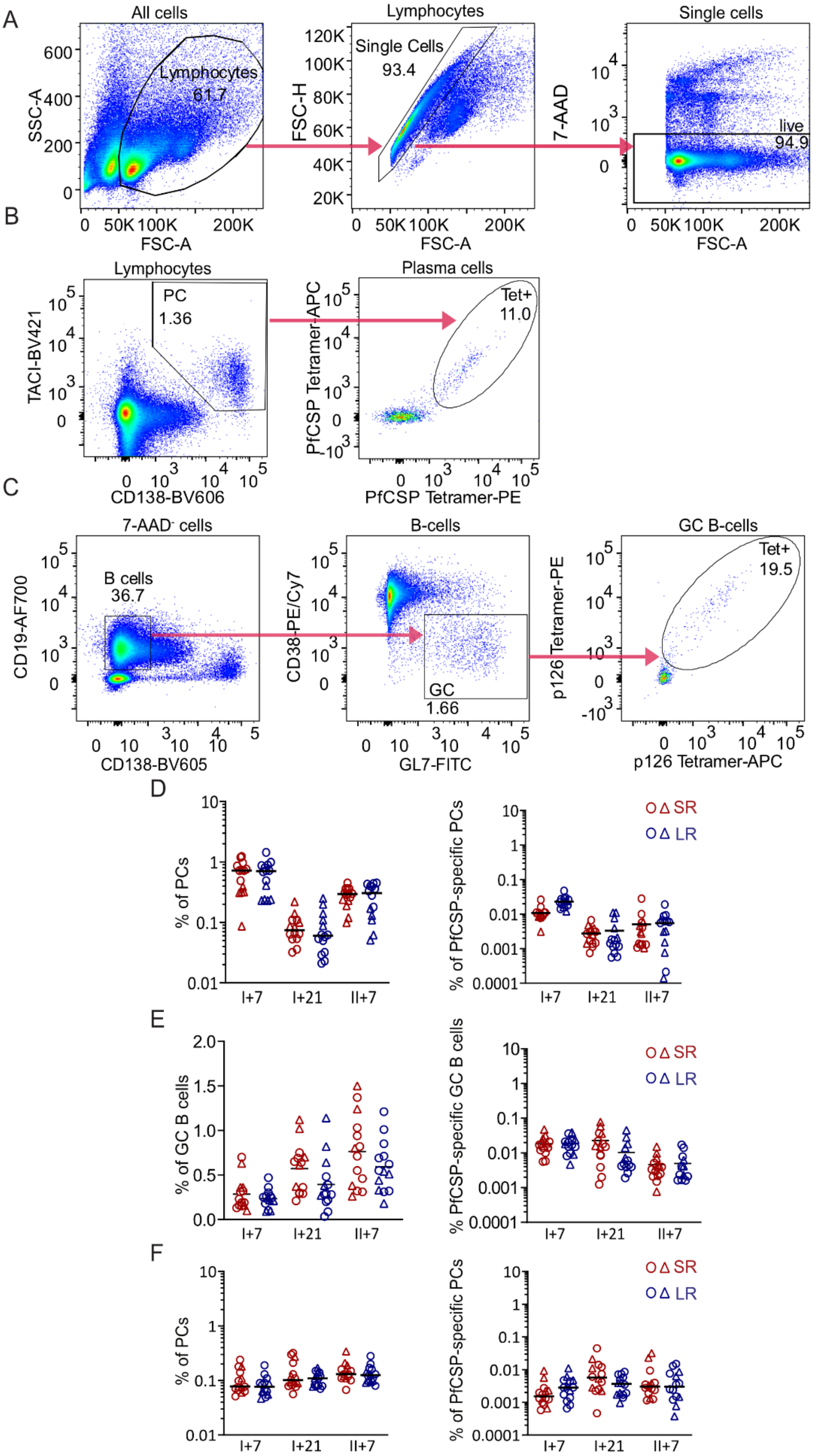



**Supplementary Figure 1: Flow cytometric gating strategy of total and PfCSP-reactive germinal center B cells and plasma cells.**

Representative flow cytometric gating strategy for the detection of live PfCSP-reactive plasma cells (PC) and germinal center (GC) B cells in single-cell suspensions from lymph node samples of C57BL/6 mice after immunization with short-repeat (SR) or long-repeat (LR) CSP FtNPs formulated in Sigma Adjuvant System (SAS). **(A)** Leukocytes were identified based on forward and side scatter parameters (FSC-A and SSC-A), followed by singlet gating based on FSC-H and FSC-A. Dead cells were excluded by 7-AAD staining.

**(B and C)** Among live 7-AAD negative cells, total PC were defined as $TACI^+CD138^+$ **(B)**, and total GC B cells as $CD19^+CD138^-GL7^+CD38^-$ **(C)**. PfCSP-reactivity was defined based on binding to two fluorescently labeled streptavidin (SA)-based tetramers, PfCSP-SA-APC and PfCSP-SA-PE.

**(D-F)** B cell response seven and twenty-one days after the prime (I+7, I+21) and seven days after the boost (II+7) **(D)** Frequencies of total (**left**) and PfCSP-reactive (**right**) splenic plasma cells (PCs) among total leukocytes or total PC, respectively. **(E)** Frequencies of total **(left)** and PfCSP-reactive **(right)** splenic germinal center (GC) B cells among total B cells or total GC B cells, respectively. **(F)** Frequencies of total **(left)** and PfCSP-reactive **(right)** bone marrow PCs among total leukocytes or total PC, respectively. Symbols represent individual animals from two different immunization experiments (triangles and circles).

**(D-F)** Arithmetic means are indicated.

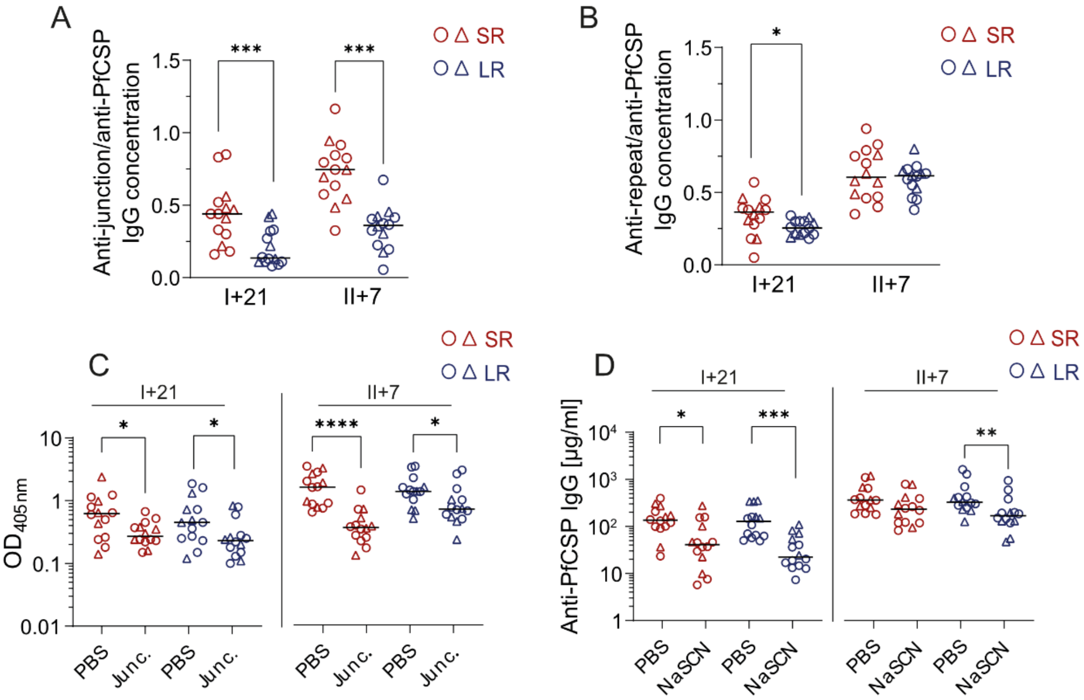



**Supplementary Figure 2: Anti-PfCSP junction and repeat serum IgG concentration and avidity**

Analysis of serum samples obtained from C57BL/6 mice immunized with SR or LR CSP FtNPs in SAS twenty-one days after the prime (I+21) or seven days after the boost (II+7). Data from two independent experiments with n=5 (triangles) or n=9 (circles) mice are shown as described in Figure 1.

**(A, B)** Ratio of anti-junction **(A)** and of anti-repeat **(B)** IgG to total anti-PfCSP IgG concentration as determined by ELISA.

**(C)** Anti-NANP serum IgG ELISA reactivity after pre-incubation with PBS or with a PfCSP junction peptide to block junction and repeat cross-reactive antibodies.

**(D)** Anti-PfCSP serum IgG avidity following treatment with PBS or NaSCN, as determined by ELISA.

**(A-D)** Arithmetic means are indicated. Statistically significant differences were calculated by two-tailed Mann–Whitney test (*$P < 0.05$; **$P < 0.01$; ***$P < 0.001$, ****$P < 0.0001$).

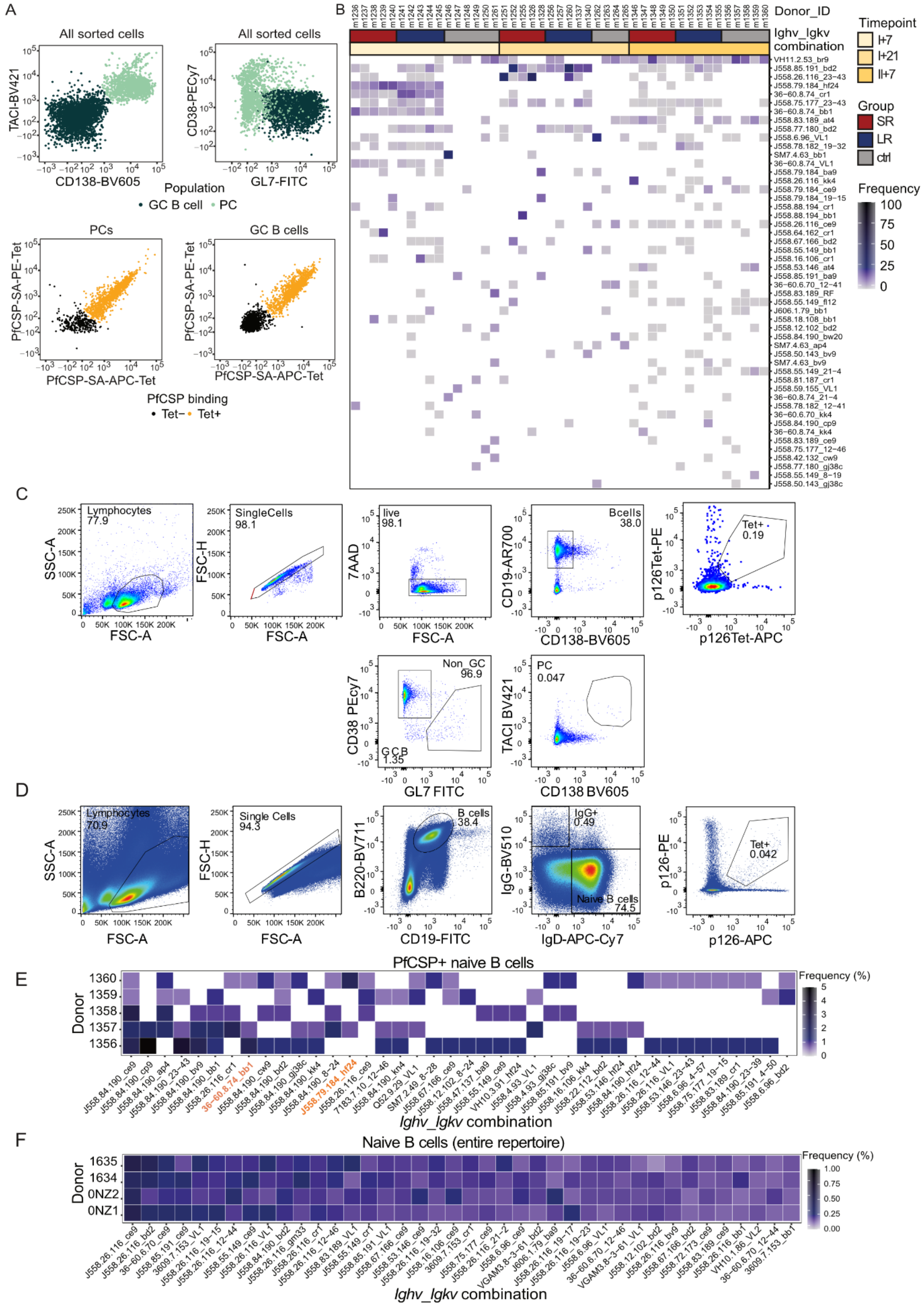



**Supplementary Figure 3: Paired Ig heavy and Ig light chain gene analysis of single isolated B cells**

Paired Ig gene analysis of single B cells isolated from C57BL/6 mice.

**(A)** Representative post-sort phenotype analysis of single isolated GC B cells and PCs from LNs. PC identity (TACI+CD138+; light green) and GC B cell identity was confirmed TACI-CD138- (dark green). PfCSP-reactivity was confirmed by two-color tetramer (Tet) stainings and reactivity with PfCSP-SA-APC and PfCSP-SA-PE tetramers (orange) for PCs and GC B cells. **(B)** Usage frequencies of the indicated Ig V gene combinations expressed by over 5% of GC B cells or PCs from the indicated animals. Only combinations detected in at least two mice at the indicated timepoints are shown (total n=4955). **(C)** Representative flow-cytometric gating strategy for the isolation of PfCSP-non-reactive GC B cells and plasma cells (PCs) from SR- or LR-immunized mice and total GC B cells and PCs from mice immunized with adjuvant only. GC B cells were identified as live singlet $CD19^{+}CD138^{-}CD38^{-}GL7^{+}$ cells and PCs as live singlet $CD138^{+}TACI^{+}$ cells. PfCSP-non-reactive cells were defined by the absence of binding to both PfCSP tetramers labeled independently with PE and APC. Cells were single-cell sorted for Ig gene repertoire analysis. **(D)** Representative flow-cytometric gating strategy for isolation of naïve B cells from non-immunized C57BL/6 mice without enrichment for PfCSP reactivity. Lymphocytes were identified by forward- and side-scatter characteristics. Doublets and dead cells were excluded. B cells were identified as $CD19^{+}$, $B220^{+}$ cells. Naïve B cells were defined as $IgD^{+}$. Cells were single-cell sorted for Ig gene repertoire analysis. **(E)** Frequencies of the top 40 *Ighv* and *Igkv*/*Iglv* gene combinations expressed by PfCSP bait-reactive naive B cells isolated from five adjuvant-only immunized animals (total n= 1365). **(F)** Frequencies of the top 40 *Ighv* and *Igkv*/*Iglv* gene combinations expressed by naive B cells isolated from four naive animals (total n= 55545).

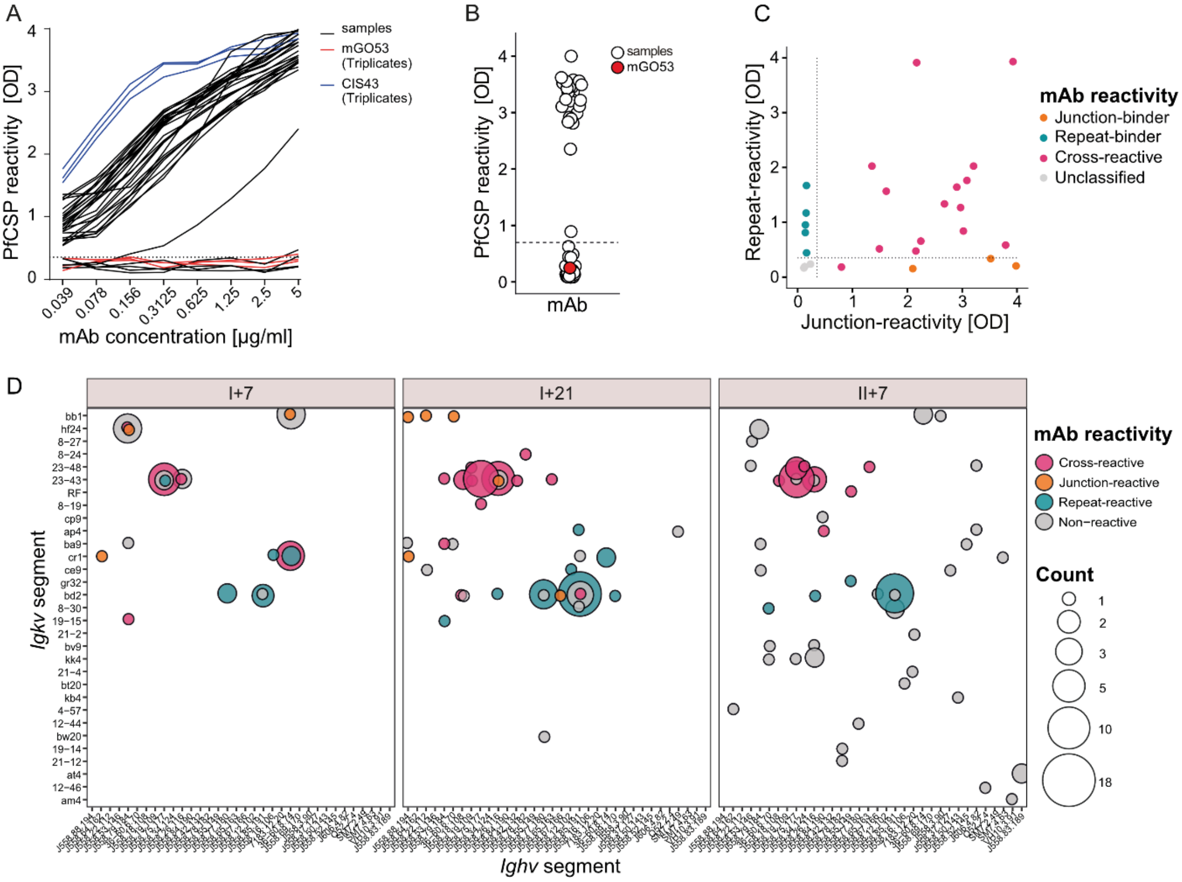


**Supplementary Figure 4: Recombinant monoclonal antibody analysis**

**(A)** PfCSP ELISA reactivity of representative mAbs. PfCSP-reactive (CIS43[22]) and non-reactive (mGO53[67]) mAbs were included. Data represent one out of 2 independent experiments. **(B)** Antibodies with binding profiles below the reactivity threshold as defined in (A), were analyzed for PfCSP reactivity using a more sensitive ELISA protocol (n= 44). A non-reactive mAb (mGO53[67]) was included. **(C)** Reactivity profiles of PfCSP-reactive mAbs determined by high-sensitivity ELISA with PfCSP repeat (NANP5) and junction peptides. **(D)** Paired *Ighv* and *Igkv* gene usage among PfCSP-reactive mAbs isolated seven or twenty-one days after the prime (I+7, I+21) and seven days after the boost (II+7) immunization with SR or LR CSP FtNPs. Dashed lines in (A) and (B) represent the threshold for reactivity.

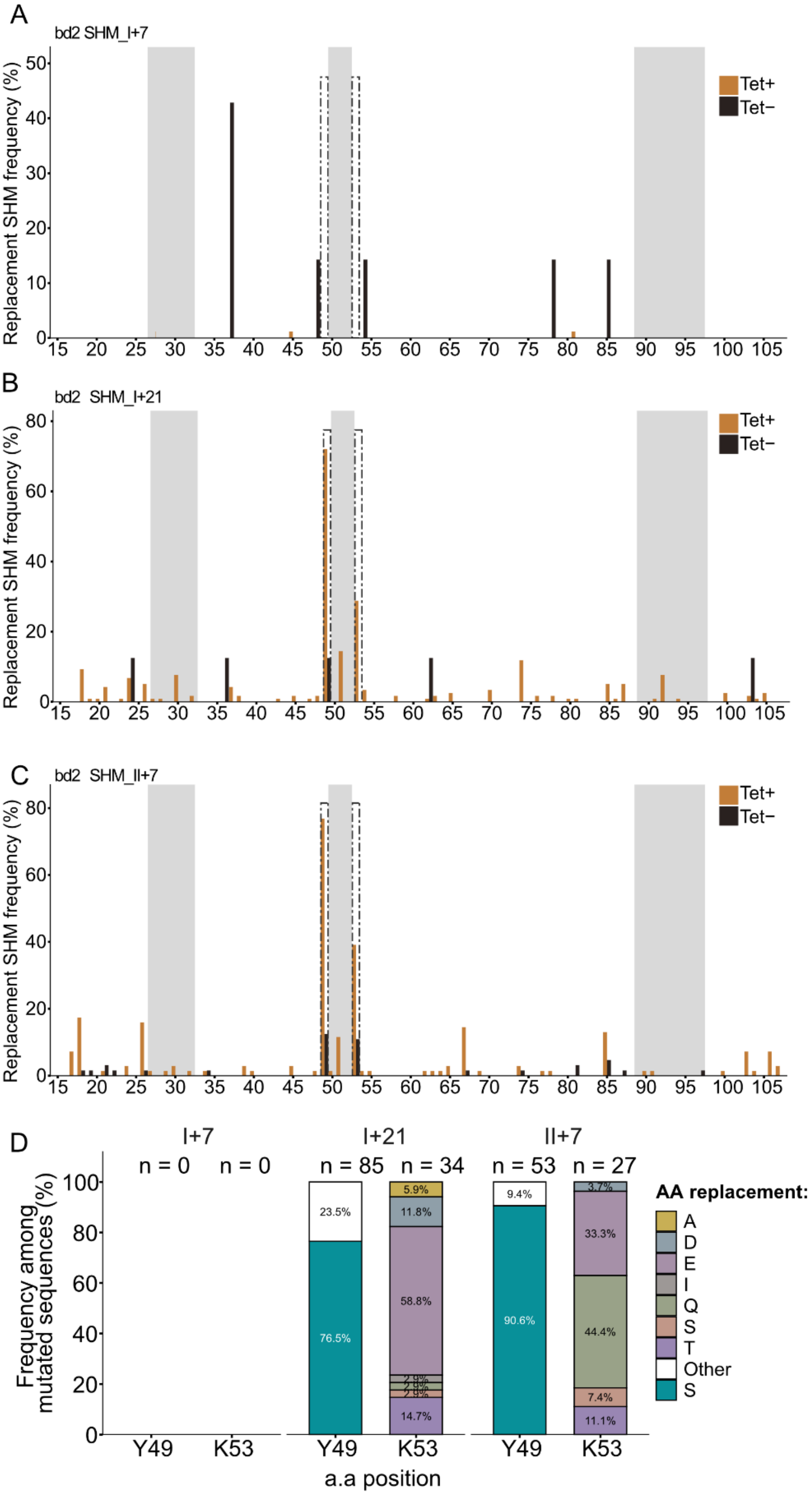



**Supplementary Figure 5: Mutation frequencies of Vκbd2 light chains**

**(A-C)** Mutation frequencies at individual amino acid positions within Vκbd2 light chain expressed by PfCSP-reactive (Tet+) and non-reactive (Tet-) germinal center (GC) B cells and plasma cells (PCs) from mice immunized with SR and LR immunogens. GC and PC populations and SR and LR immunizations were pooled, timepoints are separately for I+7 (top), I+21 (middle), and II+7 (bottom). **(D)** Stacked bar plots show the relative frequencies of individual amino acid substitutions at a.a positions 49 and 53 among PfCSP-reactive sequences carrying replacement mutations at the respective position and timepoint. Numbers above the bars indicate the number of mutated sequences. At position 49, Y49S is highlighted in teal, while all other substitutions are grouped in white.
